# *Functional Analysis and Transcriptional* Profiling of the Atypical Ma NLR Conferring Broad-Spectrum Resistance to Root-Knot Nematodes

**DOI:** 10.64898/2026.12.08.772191

**Authors:** Simon B. Saucet, Jerome Monroe Bernardino, Lydia Ottenwaelder, Ariane Fazari, Claire Caravel, Daniel Esmenjaud, Cyril Van Ghelder

## Abstract

Root-knot nematodes (RKNs), *Meloidogyne spp*., are major threats to agriculture worldwide. Genetic resistance to RKNs in plants is scarce and mainly relies on Nucleotide-binding (NB) and Leucine-rich repeat (LRR) receptor (NLR) genes. The *Ma* gene encoding a TIR-NB-LRR (TNL) in *Prunus cerasifera*, is the sole gene that confers total resistance to all RKN species tested to date. Its structure is also unique as it includes a peculiar C-terminal region made of five C-terminal jelly roll/Ig-like domains (C-JID) presumably involved in pathogen’s effector recognition. Although the *Ma* gene features are now well characterized, the functional mechanisms of the Ma receptor and the downstream signalling it activates are still a conundrum. In this study, we first assess some of the *Ma* gene features for their requirement in the RKN resistance. Using a golden gate cloning approach coupled with *Prunus* hairy roots infection tests, we tested different chimeras resulting from domain swaps between *Ma* resistant and susceptible alleles. We showed that the golden gate-reassembled R and S alleles recapitulated the expected phenotypes. We then demonstrated that the promoter region was not decisive for the *Ma* resistance while specific coding modules were required for resistance. Secondly, we investigated the transcriptional response of *P. cerasifera* in the compatible (susceptible clone) and incompatible (*Ma*-carrier clone) interaction with RKN. Our analysis showed that among the differentially expressed genes detected in the resistant accession in response to RKN, numerous key factors of the effector-triggered immunity were detected along with other noteworthy gene families. Altogether, this study identifies *Ma* critical features for RKN resistance and provides insights into the transcriptional responses associated with resistant and susceptible interactions between *P. cerasifera* and RKNs.

## Introduction

The *Meloidogyne* genus, commonly named as root-knot nematodes (RKN), contains approximately 100 species that are able to infect most, if not all, cultivated plants, thus representing a massive concern for agriculture worldwide (J. T. Jones et al. 2013). As nematicides are progressively removed due to their high toxicity, the use of combined agricultural methods including crop rotations, service plants, and resistant rootstocks represent a trustworthy alternative (Forghani et Hajihassani 2020). The understanding of plant natural resistance to RKN is crucial to develop alternative strategies for sustainable agriculture. In this context, efforts have been made to discover new sources of resistance over the past 30 years. Model plants usually do not exhibit strong and interspecific natural resistance to RKN which impedes mechanistic study of such resistance processes. Plant resistance (R) genes encode receptor-like kinases (RLK), receptor-like proteins (RLP) or nucleotide-binding and leucine-rich repeat receptors (NLRs). Upon pathogen perception, they trigger immune responses restricting or even arresting pathogen development (J. D. G. Jones et Dangl 2006). So far, only few R genes have been identified to control particular *Meloidogyne* populations or species at best. Year after year, perennials are subjected to pathogens pressure which reinforces the need for strong and durable resistance sources (Saucet et al. 2016). In *Prunus cerasifera*, the *Ma* gene confers a resistance, at least, to *Meloidogyne incognita, M. arenaria, M. javanica, M. floridensis, M. ethiopica* and *M. enterolobii* (Duval et al. 2019). During the early steps of the infection, *M. incognita* penetrates the roots of susceptible (S) and resistant (R; Ma-carrier) *P. cerasifera* in a similar manner. Within a few hours, the parasitic juveniles stage 2 (J2s) of *M. incognita* will penetrate just above the root apexes, reach the apex (meristematic area), turn 180 degrees, and go higher following the centre cylinder to establish their feeding site (Khallouk et al. 2011). During all its journey, the J2 will penetrate between cells causing much less cell damage than during other nematode penetrations such as cyst nematodes (Jones et al. 2013). During the attempt to induce the feeding site, the *Ma* gene is most likely requested to trigger the incompatible interaction between the nematode and the host plant. Ma is a NLR from the TIR (Toll/Interleukin-1) - NLR sub-family (TNL). In addition to its canonical TNL structure, Ma carries an exceptional five Post-LRR C-terminal Jelly roll/Ig-like Domains (C-JID or PL-CJID; Pfam PF20160 / IPR045344) encoded by 5 consecutive exons (Claverie et al. 2011). The PL-CJID is specific to TNLs (*i.e*. absent in the two other NLR subfamilies, the Coil-coiled-NB-LRR (CNLs) and RPW8-like-NB-LRR (RNLs)), despite not always being present or heavily mutated (Van Ghelder et al. 2019; Simon B. Saucet et al. 2021). In addition, the effector triggered immunity (ETI) engaged by NLR is characterized by their oligomerization upon pathogen detection (mostly tetrameric and pentameric resistosomes for TNL and CNL or RNL, respectively) leading to, among other, a production of reactive oxygen species, calcium influx, transcriptional reprogramming, and ultimately a localized programmed cell death called hypersensitive response (HR) (Zhou et Zhang 2020; Huang et al. 2023). In between pathogen NLR-mediated perception and HR, the plant host response involves a diversity of factors including key actors of plant immunity, transcription factors, phytohormones regulators, or calcium modulators. Recent transcriptional studies have highlighted some of these crucial components in other crop plants in response to RKN (Khanal et al. 2025; Goode et Mitchum 2025; Shukla et al. 2018). Within the *Prunus* genus, this 5 PL-CJID structure is shared but contains most of the polymorphism observed between *Ma* orthologs. The *RMja* gene (*Ma* ortholog in almond) has a different spectrum of resistance as it confers a resistance to *M. arenaria, M. javanica, M. ethiopica* and *M. enterolobii* but not to *M. floridensis* and *M. incognita* (Duval et al. 2019; Van Ghelder et al. 2018). PL-CJID domains of model TNLs have been shown to directly interact with pathogen secreted effector proteins (Ma et al. 2020; Martin et al. 2020; Rao et al. 2025). Considering the role of those functionally assessed PL-CJID, the duplicated Ma PL-CJIDs are hypothesized to increase the nematode detection capability hence the resistance to *Meloidogyne* full spectrum. Yet, the mechanistic behind the *Ma* gene and the response of *Prunus* species to RKN attacks overall and more specifically, the downstream second messengers of the Ma-mediated retaliation are unknown. Therefore, we aimed to give a first insight of (i) the key features of the *Ma* gene that are required for resistance and (ii) the transcriptional reprogramming occurring in *Prunus* upon RKN infection. Using a golden gate cloning approach coupled with *Prunus* hairy roots infection tests, we functionally assessed the swap of promoter regions and exon encoding domains between the susceptible and the resistant alleles of *Ma*. Thus, we highlighted *Ma* gene features for their requirement in the RKN resistance. In addition, we used a comparative RNAseq approach between RKN-infected or healthy susceptible and resistant *Prunus* accessions. Overall, we characterized *Ma* critical features for RKN resistance and dissected the transcriptional response triggered by this unusual NLR in plants.

## Material and methods

### Nematode material and inoculation

*Meloidogyne incognita* from the *Meloidogyne* collection of INRAE of Sophia Antipolis was maintained on susceptible tomato plants (*Solanum lycopersicum* var. ‘Saint-Pierre’). RKN identity was routinely verified using molecular markers (Randig et al. 2002). Plants were maintained in a greenhouse at 20-30°C for 2 months. Roots displaying significant number of galls and egg masses were either (i) put onto a sieve in a mist chamber and used for *in vivo* inoculation (transcriptomic assay) or (ii) ground in bleach (0.2%) to purify eggs through series of sieves for *in vitro* inoculation. After hatching out of eggs, *M. incognita* stage 2 juveniles were retrieved in tap water and counted. For the *in vivo* inoculation, nematode solution was diluted at the approximate concentration of 3000 nematodes per ml. 5 ml of this suspension was used to inoculate each plantlet. For the *in vitro* inoculation, RKN were then sterilized using different washings (Streptomycin solution 0.7%, HgCl2 0.003%, sterilized water) through Swinex ® devices. Sterile RKNs were then collected from the filter and resuspended into Phytagel^TM^. A drop of this suspension was deposited onto the selected tips of plum transformed hairy roots growing in Petri dishes. Presence or absence of galls was then assessed 2 weeks after inoculation.

### Plant material

Plantlets of *Prunus cerasifera* cv. ‘P. 2032’ (‘Myrabi’ – Susceptible to RKN) and ‘P2175’ (Ma-carrier – Resistant to RKN) were maintained *in vitro* in a growth chamber at 21°C with 16 hours light and 8 hours dark cycles. For the *in vivo* inoculation test, both cultivars were acclimatised in perlite soil (*in vivo*) at 24°C (light 16/8 hours) for 3 weeks. Then, plantlets were transferred into 50 ml pierced Falcon tubes containing sterilized sandy soil. One week later, the 20 most homogeneous plants (5 per conditions) were selected to be inoculated or not with approximately 15 000 *M. incognita* juveniles stage 2. After 48h (hereafter noted 2 days post-inoculation - 2 dpi), root apexes of each plants were retrieved and weighted (approximately 120-130 mg of fresh tissue per tube), and separately flash frozen in liquid nitrogen and stored in 2ml tubes at -80°C before RNA extractions. *In vitro* plantlets of *Prunus cerasifera* cv. P. 2032 (Myrabi) were used for subsequent plant transformation. Two-to-three centimetres high plum trees were taken off the growing callus and transplanted in a neutral medium (Skoog medium free of phytohormone) before plant transformation.

### Golden Gate cloning

The DNA fragments of interest were amplified using high fidelity phusion DNA polymerase (ThermoFisher scientific) and extracted from agarose gel after separation by electrophoresis using Qiagen gel extraction kit. Each DNA fragment was then cloned using a selection of vectors from a Golden Gate cloning toolbox (Engler et Marillonnet 2014). Assembly into Golden Gate vectors was performed in a thermocycler using a suite of digestion and ligation steps ((37°C 10 min, 16°C 10 min) x3, 37°C 5 min, 67°C 10 min). The reaction product was then transferred into competent Escherichia coli (DH5α) competent cells and positive clones were selected using colony PCR. Assembled level 2 binary vectors were transferred to *Agrobacterium rhizogenes* AR1193 through electroporation.

### Agrobacterium rhizogenes–mediated plant transformation and hairy root isolation

*Agrobacterium rhizogenes* strains (AR1193 containing binary vector of interest) were streaked from glycerol stock onto LB agar-containing petri dishes with appropriate antibiotics and kept in an incubator at 28°C for 40 to 44 hours. Bacteria were then collected in distilled water and diluted in a 100ml at final OD600=0.1. Each step of the process was undertaken in the highest level of sterilization possible. Beckers containing the bacterial solution were therefore covered during any transportation outside the laminated flow hood. Young plum trees multiplied *in vitro* were added to the bacterial solution. Each Becker containing plum trees in the *A. rhizogenes* solution were placed in a sonication bath for 30 seconds and vacuumed for 5 minutes to allow infiltration of the bacterial solution into the plum leaves. Each infiltrated tree was transferred onto large petri dishes containing a neutral growth medium (Skoog medium free of phytohormone) and kept at room temperature (21°C) in the dark for 48h. After this incubation time, plants were transferred into distilled water containing cefotaxime at 200 **μ**g/ml for 1 to 2 hours and then transferred into large Petri dishes containing neutral medium with cefotaxime at 100ug/ml. Petri dishes containing the infiltrated trees were kept at 21°C in 16 hours daylight. Approximately 4 weeks post-infiltration, transgenic roots emerged from the infiltrated leaves. They were screened under stereo microscope with UV filter in order to identify transgenic hairy roots expressing the mCherry marker integrated in the transgene. Such roots reaching at least 5 cm long were cut off the leaves they emerged from and transferred into new petri dishes containing neutral medium and cefotaxime 100**μ**g/ml and kept in the dark at 21°C. Transgenic roots were propagated through continuous transfer into new Petri dishes every month and cefotaxime was removed from the medium with the complete disappearance of *A. rhizogenes* bacterial colonies. Roots were sampled for RNA extraction and then phenotyped using *in vitro* nematode inoculation assay.

### Preparation of RNA from root tissues

Root samples were retrieved from -80°C and were immediately ground with 2 sterile stainless steel beads per tubes and 800 µl of extraction buffer (CTAB 2.5%, PVPP 2%, Tris-HCL 100mM, EDTA 25 mM, NaCl 2M, β-mercaptoethanol 2%) using MM301 Retsch grinder (at 30Hz for 1 minute). After 30 minutes incubation at 65°C, 800 µl of Chloroform/Isoamyl alcohol (CI; v/v; 24/1) was added and centrifuged (16000g - 8 min - 4°C). The supernatant was retrieved and the same volume of water-saturated Phenol (pH 4.5-5)/Chloroform/Isoamyl alcohol (PCI; v/v; 25/24/1) (App. 700 µl) was added and centrifuged. A second step with CI was carried out and the supernatant was retrieved and mixed with 500 µl NaCl 5M and 500 µl of isopropanol and stored overnight at -20°C. After centrifugation (16000g - 20 min - 4°C), two cleaning steps were carried out with ethanol 70% and centrifuged (16000g - 8 min). The pellet was let dry until the absence of ethanol residue and resuspended in 30 µl of buffer EB (Qiagen). A first control on samples was performed using a nanodrop 2000. Genomic DNA was removed from samples using the kit TURBO DNA-free (Ambion) following the supplier’s instructions. Samples were assessed with a nanodrop and a bioanalyzer 2100 (Agilent). All the samples with the following characteristics were retained and the three most homogeneous per condition were retained for RNA sequencing. (260/280 and 260/230 OD Ratios between 2.07 and 2.17, RIN scores between 7 and 9.3 and total RNA quantity between 4.1 and 10.4 µg). For expression analysis of *Ma* allele chimeras, cDNA syntheses were carried out using the Maxima H Minus First Strand cDNA Synthesis Kit (ThermoFisher scientific) following the supplier’s instructions.

### Verification of transgene insertion and expression

PCR were conducted on cDNA to check transgene expression, using primers listed in **Table S1** and Taq DNA polymerase kit (Bioline) following the supplier’s instructions. PCR were carried out through 35 successive cycles and primer annealing temperatures according to primer predicted melting temperature. PCR products were loaded in 1.5% agarose gels and fragments were extracted and purified using MinElute® gel extraction kit (Qiagen). A Cleaved Amplified Polymorphic Sequence (CAPS) approach was used to discriminate the R and S alleles. Purified amplicons were suspended in a 10x buffer and either of the following restriction enzymes: Pag1 (BspH1) or Sal1. A total of 10 µL served as the final volume for each reaction, which was incubated in a thermal bath at 37 °C for 2 hours. The construct containing the five PL-CJID such as P2032 Ma^P2175^ RRRR, P2032 Ma^P2175^ SRRS and P2032 Ma^P2175^ RSRR were verified using the primers SS42/SS291 (designed in the PL-CJID 4 and 5) and Pag1 restriction enzyme (illustrated in **Figure S1A**). No transgenic roots were produced for P2032 Ma^P2175^ RRSR. Regarding the PL-CJID truncated versions (*i.e*. PL-CJID 1 to 4, PL-CJID 1 to 3 and PL-CJID 1; no transgenic roots produced for PL-CJID 1 to 2), the primers SS302 and SS303 (designed in the LRR and PL-CJID 1) with the enzyme Sal1 have been used.

### Stranded mRNA Library construction procedure and sequencing

mRNA were enriched and purified using oligodT beads. Fragmentation of the RNA and first-strand cDNA was generated using random N6-primed reverse transcription, followed by a second-strand cDNA synthesis with dUTP instead of dTTP. The synthesized cDNA was subjected to end-repair and then was 3’ adenylated. Adaptors were ligated to the ends of these 3’ adenylated cDNA fragments. Prior to PCR amplification, the dUTP-marked strand is selectively degraded by Uracil-DNA-Glycosylase(UDG). The remaining strand is amplified to generate a cDNA library suitable for sequencing. Single strand DNA is cyclized by splint oligo and DNA ligase. The sequencing was performed on DNBSEQ (DNBSEQ Technology) platform to produce paired-ends 150 bp reads (stranded 150PE).

### Data filtering and bioinformatics

Quality Control and filtering were performed on raw reads using SOAPnuke v1.5.2 with the following parameters (-l 15 -q 0.2 -n 0.05). Then filtered clean reads were aligned on the reference *Prunus persica* v2.0 from NCBI (GCF_000346465.2_Prunus_persica_NCBIv2) using HISAT2 v2.0.4 with the following parameters (--sensitive –no-discordant –no-mixed -l 1 -X 1000 -p 8 –rna-strandness RF). Reads were aligned to the reference *P. persica* genes with Bowtie2 v2.2.5 and then used RSEM (v1.2.8) to calculate the gene expression level of each sample. The alignment result passes the second quality control with an average mapping ratio with genome and the gene dataset of 64.59% and 67.70%, respectively. Then analyses for differential gene expression were performed using the analysis method DESeq2 (negative binomial distribution) with the method described in (Love et al. 2014), with |log2FC| ≥0 and Qvalue ≤ 0.05. According to the results of differential gene detection, the R package pheatmap (with default parameters) was used to perform hierarchical clustering analysis on the union set differential genes.

### Subtilase and Laccase gene families analysis

124 subtilase and 48 laccase sequences from *Arabidopsis thaliana* and *Prunus persica* were retrieved based on the functional annotation available on TAIR (https://www.arabidopsis.org), and GDR (https://www.rosaceae.org), respectively. Sequences were aligned with MUSCLE (v3.8.31) configured for highest accuracy (MUSCLE with default settings). The phylogenetic trees were reconstructed using the maximum likelihood method implemented in the PhyML program (v3.1/3.0 aLRT). The WAG substitution model was selected assuming an estimated proportion of invariant sites (of 0.003 and 0.095) and 4 gamma-distributed rate categories to account for rate heterogeneity across sites. The gamma shape parameter was estimated directly from the data (gamma=1.097 and 1.292). Reliability for the internal branch was assessed using the aLRT test (SH-Like).

## Results

### Both R and S Ma alleles are expressed in the resistant heterozygous P2175 *Prunus* accession

The resistant plum to RKN, *P. cerasifera* P2175, is heterozygous at the *Ma* locus (*Ma*^P2175^ R/*Ma*^P2175^ S). In order to explore the functionality of *Ma* alleles toward resistance to RKN, we analysed *Ma*^P2175^ R and *Ma* S alleles from the *P. cerasifera* P2175 accession. Previous works demonstrated that *Ma*^P2175^ S does not confer resistance, as the progeny of crosses between P2175 and homozygous susceptible *Prunus* accessions segregate in a 1:1 resistant-to-susceptible ratio (Claverie et al. 2011). A major difference between those two alleles is a large 2.4 Kb sequence present in the putative promoter of *Ma*^P2175^ R and absent in *Ma*^P2175^ S, approximately 400 bp before the START codon (**Figure 1A**). In addition, other short portions differ between *Ma*^P2175^ R and *Ma*^P2175^ S along the remaining 3Kb sequence with several indels, and mutations. The estimated terminator region is identical between *Ma*^P2175^ R and *Ma*^P2175^ S except 9 mutations and 7 successive thymine insertions in *Ma*^P2175^ S. Within the coding region, we identified 104 non-synonymous mutations mainly located in the LRR and the PL-CJID domains. We identified two 3-amino acid deletions within *Ma*^P2175^ S; one in the end of PL-CJID n°3 and one in the end of PL-CJID n°4. We first assessed *Ma* alleles expression in P2175. We isolated P2175 mRNA and synthesized cDNA. We then amplified a 427 bp fragment between PL-CJID n°4 and 5 of *Ma* sequences from the total cDNA pool (using SS42/SS291 primers) which was purified and sequenced. Within this gene sequence, 25 mutations can be identified between *Ma*^P2175^ R and *Ma*^P2175^ S. For the mutations covered by the sequencing with clean results, two overlapping peaks were obtained in the sequencing chromatogram at those specific mutation positions indicating that both *Ma*^P2175^ R and *Ma*^P2175^ S are expressed **(Figure 1B)**. On the other hand, both susceptible alleles present in the susceptible accession P2032 (*Ma*^P2032^ S1 and *Ma*^P2032^ S2) are transcribed and can also be discriminated using SNP analysis **(Figure 1C)**. Overall, all *Ma* alleles are expressed but only *Ma*^P2175^ R confers resistance to RKNs.

**Figure 1.**
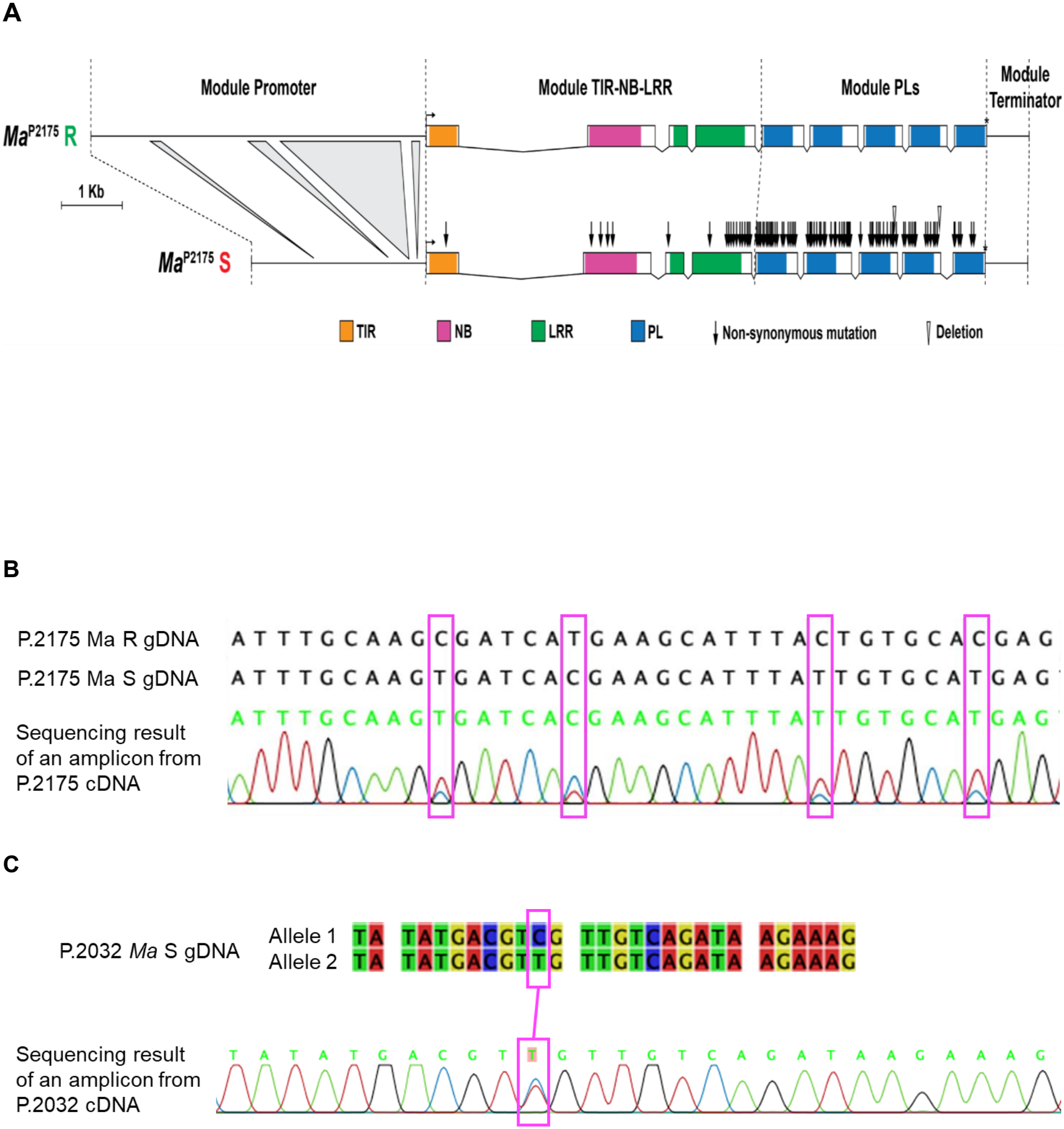
Comparison of *Ma* alleles in *P. cerasifera.* **A.** Representation of both R and S alleles of the *Ma* gene in *P. cerasifera* P2175. Exons are depicted by rectangles and coloured according to the protein domain they are coding for. Introns are represented by segments linking boxes. Grey triangles indicate indels that exist between both alleles. Black arrows indicate non synonymous mutations. The arrows pointing to the right indicate the start codon and the asterisks represent the stop codon. The four modules that are used in this study are represented above. The four modules are sequences cloned from *Ma* wild-type alleles and are composed as: a promoter module, a module gathering the sequence encoding the canonical TIR, NB, LRR domains, a module ‘PLs’ standing for the five PL-CJID region, and a module including the terminator region. **B.** Sequencing chromatograms illustrating SNP detection between expressed *Ma* alleles in *P. cerasifera* P2175 *Ma*^P2175^ R and *Ma*^P2175^ S amplified from P2175 cDNA. **C.** Visualization of both expressed alleles in the susceptible *P. cerasifera* P2032 *Ma*^P2032^ S^1^ and *Ma*^P2032^ S^2^ amplified from P2032 cDNA. Purple boxes show SNP between alleles. On the chromatograms, red, green, blue and black pics represent T, A, C and G nucleotides.

### Absence of Ma S function resides in its coding region

We then tested Ma^P2175^ R and Ma^P2175^ S for functional resistance to RKNs. We undertook a genetic modular approach to construct chimeras between *Ma*^P2175^ R and *Ma*^P2175^ S using a Golden Gate (GG) cloning approach. This process enables the directional assembly of genetic modules in one cloning reaction. We designed 4 main modules: the promoter module, the TIR-NB-LRR module, the PL-CJID (PL) domains module and the terminator module (**Figure 1A**, **Table 1**). We cloned each of those modules from *Ma*^P2175^ R and *Ma*^P2175^ S and reassembled wild-type (WT) and chimeric *Ma* alleles into GG compatible binary vectors for plant transformation. Each WT and chimeric allele was then transferred into the *P. cerasifera* P2032 accession susceptible to RKNs. This accession carries two *Ma* alleles highly similar to *Ma*^P2175^ S alleles whose expression was detected in P2032 for both alleles (**Figure 1C**). We opted for a transformation process through *Agrobacterium rhizogenes,* as whole plant regeneration via *A. tumefaciens* is nearly impossible in this species (Bosselut et al. 2011; Claverie et al. 2011). Thus, we obtained stable transgenic roots growing in a medium with minimum nutrients. We integrated an mCherry cassette within the transgene in order to select and isolate transgenic roots, as well as to monitor the presence of the transgene along the production and tests of those roots. We then assessed the resistance or susceptibility of those transgenic hairy roots to RKN (*M. incognita*) by inoculating sterilised nematodes *in vitro* as detailed in (Claverie et al. 2011).

**Table 1:** Summary of the different constructions and phenotypes obtained. EV: empty vector, RL: resistant line, SL: susceptible line and NT: not tested.*no corresponding transcripts have been detected.

| **Designation** | **Module construction** |  |  |  | **Phenotype** |
|  | **Promotor** | **TNL** | **PL1-5** | **Terminator** |  |
|---|---|---|---|---|---|
| 2032 (EV) | - | - | - | - | S |
| 2175 (EV) | - | - | - | - | R |
| 2032-SL | S | S | S | S | S |
| 2032-RL | R | R | R | R | R |
| 2032-RSSR | R | S | S | R | S |
| 2032-SRRS | S | R | R | S | R |
| 2032-RSRR | R | S | R | R | S |
| 2032-RRSR | R | R | S | R | NT |
| 2032-RL PL1-4 | R | R | PL1 to PL4 | R | S* |
| 2032-RL PL1-3 | R | R | PL1 to PL3 | R | S* |
| 2032-RL PL1-2 | R | R | PL1 to PL2 | R | NT* |
| 2032-RL PL1 | R | R | PL1 | R | S* |

In order to conduct our inoculation test on *Prunus* transgenic hairy roots, for each transgenic line, we selected and tested 4 independent stable transformants. As expected, P2175 and P2032 accessions overexpressing GUS-GFP (regulated by a 35S promoter and 35S terminator) showed resistant and susceptible phenotypes, respectively, as indicated by the absence or presence of galls at 14 dpi (**Figure 2A and 2B**). We then tested P2032 carrying either the *Ma*^P2175^ R or *Ma*^P2175^ S allele. Both alleles were assembled using the 4 GG modules presented above (**Figure 1**) and will therefore be designated as *Ma*^P2175^ RRRR (for *Ma*^P2175^ R allele) and *Ma*^P2175^ SSSS (for *Ma*^P2175^ S allele); each letter corresponding to: first the promoter, second the TIR-NB-LRR, third the PL-CJID and forth the terminator modules. The *Ma*^P2175^ RRRR reassembled with the GG method provided resistance to RKN in P2032 whereas *Ma*^P2175^ SSSS did not with absence and presence of galls at 14 dpi, respectively (**Figure 2C and 2D**, **Table 1**). This result confirms that the concept of modular approach using golden gate cloning is relevant to study *Ma* resistance in *Prunus* genetic background. Expressions of the different transgenes were validated using a Cleaved Amplified Polymorphic Sequences (CAPS) assay (see Methods) on cDNA from transformed roots (**Figure S1).**

**Figure 2.**
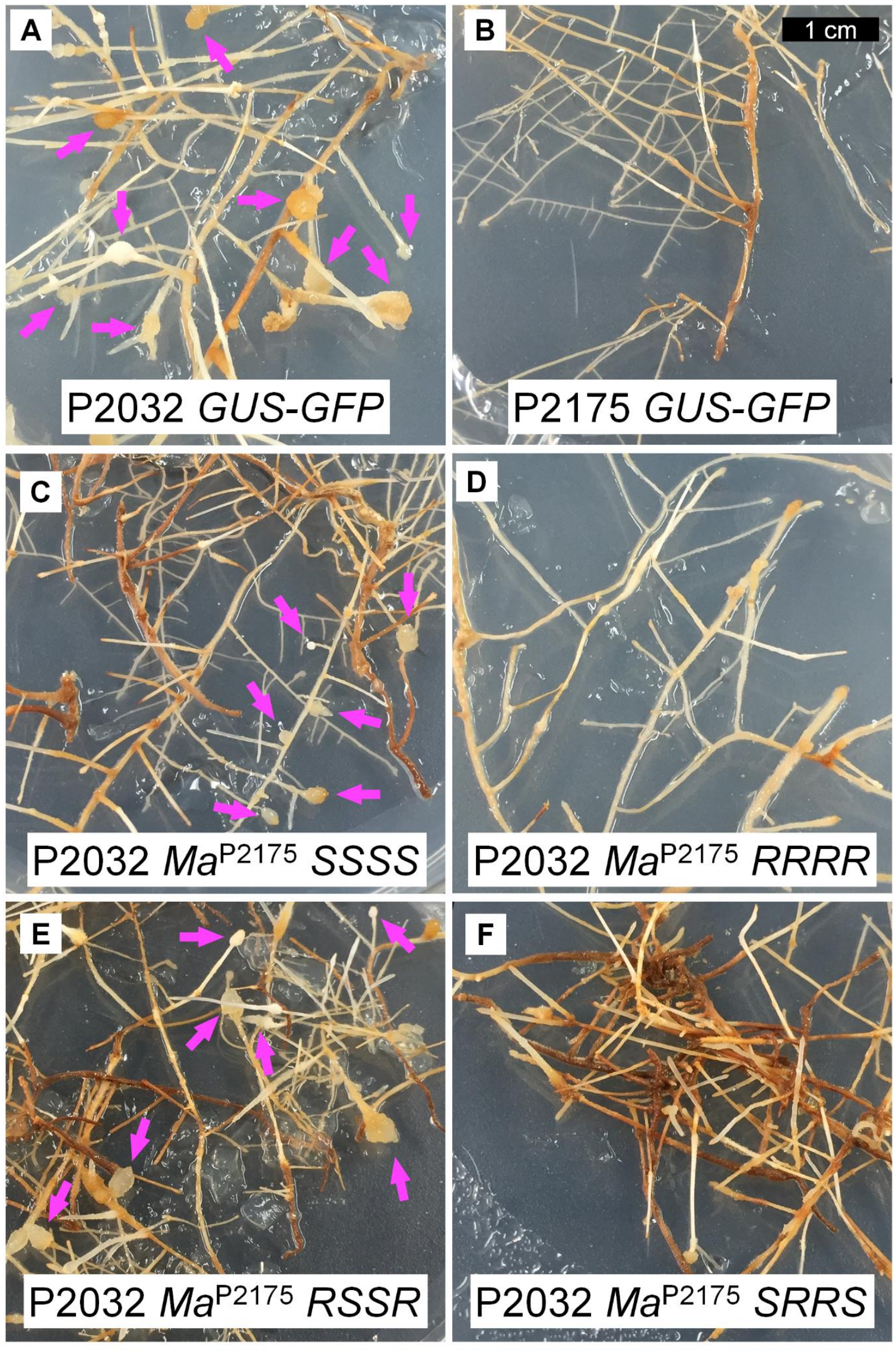
Phenotypes of *Prunus* hairy roots from Ma WT and chimeras upon *in vitro* RKN infection. Pictures A-F show susceptibility/resistance to *M. incognita* in different transgenic *Prunus* hairy roots. *Prunus* accession and transgene are indicated in white boxes on the picture. The ‘R’ or ‘S’ letter indicates if the Ma module (Promoter, TIR-NB-LRR, 5 PL-CJIDs or terminator) used is from the resistant or susceptible *Ma* allele from P2175, respectively. Galls are indicated by magenta arrows. Pictures were taken 2 weeks after inoculation.

We then assessed whether the *Ma*^P2175^ regulatory regions were able to function together with *Ma*^P2175^ coding sequences for resistance toward RKNs. We therefore swapped their promoters and terminators and transferred them into P2032. P2032 carrying *Ma*^P2175^ SRRS was resistant to RKN (**Figure 2F**) suggesting that, despite large deletions, the *Ma*^P2175^ S promoter is functional and allows a production of *Ma* resistant gene transcripts, in a sufficient amount, to confer RKN resistance. Conversely, the P2032 carrying *Ma*^P2175^ RSSR showed presence of galls (**Figure 2E**) thus confirming that the RKN resistance from *Ma*^P2175^ resides in its coding sequence. Finally, we tried to swap the TIR-NB-LRR and PL-CJID modules from both alleles. We managed to build P2175 *Ma* R regulatory sequences with PL-CJID in combination with *Ma* S TIR-NB-LRR chimeras (*i.e.* Ma^P2175^ RSRR) and to produce hairy roots for our test. Even though expression of such chimera was detected, it was not functional for RKN resistance suggesting a requirement of the TNL module from the R allele and/or a possible incompatibility between *Ma* S TIR-NB-LRR and *Ma* R PL-CJID modules for function (**Figure S2,** **Table 1**). On the other hand, we tried to produce the other possible module combination, *Ma*^P2175^ RRSR chimera. Despite several attempts, we failed to produce any *Ma*^P2175^ RRSR hairy roots to test in infection assays.

Finally, we assessed the requirement of the different PL-CJIDs in the Ma-mediated resistance. We transformed P2032 with the resistant modules (resistant line - RL) and sequentially removed PL-CJIDs domains in independent constructions (**Figure S3**). Except for the 2032-Resistant Line (RL) PL1-2 chimera for which we failed to generate hairy roots, the observed phenotypes on 2032-RL PL1-4, 2032-RL PL1-3, and 2032-RL PL1 chimeras were all susceptible. Unfortunately, when we assessed the transgenic roots (screened using the red fluorescence as a marker for transgene integration) transformed with PL-CJID truncated versions of *Ma*, we failed to specifically detect any corresponding transcripts. Consequently, these results prevent any interpretation of observed phenotypes. This evokes the possibility of incorrect transgene insertions, although degradation of the chimeric transcripts may also explain their absence.

Taken together, our results demonstrate the feasibility of using a modular cloning strategy in a complex plant model to investigate pathogen resistance genes. We ruled out a major contribution of the regulatory region to the resistance phenotype and showed that resistance is primarily determined by the coding sequence of the *Ma* gene. However, extensive modifications of the coding region, including the exchange of entire modules or the truncation of exon-encoded domains, consistently resulted in either susceptibility or the absence of a detectable phenotype. Although several hypotheses could explain these outcomes, they collectively highlight the critical importance of NLR structural integrity and stability for resistance function.

### Global transcriptomic responses of susceptible and resistant *Prunus* accessions to RKN infection

We assessed the early transcriptomic response triggered by the *Ma* gene in the R *Prunus* accessions P2175 in presence of RKN, and compared it with the response observed in the S P2032. Because *M. incognita* J2s penetrate the roots of both accessions within the first hours after contact, early stages of the interaction are particularly relevant for investigating *Ma-*associated resistance, which is presumed to act before the establishment of feeding sites. This timepoint limits indirect secondary response as well, which may hide important determinants of the early response. A strong inoculum pressure was applied to both accessions using 15 000 *M. incognita* J2. At 2dpi, the susceptible *P. cerasifera* P2032 display 1589 differentially expressed genes (DEGs) (Qvalue <0.05). Under the same conditions, 4257 DEGs (Qvalues< 0.05) were detected in P2175. Upregulated genes were slightly more present than downregulated ones in both accessions in a similar proportion (approx. 55% of DEGs) **(Figure 3A)**. Except for few outliers, the level of differential expression appeared to be moderated (|log2(FC)| <4), which may be linked with the early stage of the interaction **(Figure 3C and 3D)**. The majority of DEGs are specific to the clone response, either up or down regulated in P2175 or P2032 (**Figure 3B)**. A total of 485 genes showed the same pattern of expression following nematode infection in both accessions, which suggests that these genes may participate in common responses to RKN infection, regardless of resistance status (202 are commonly downregulated while 283 are upregulated in both clones in response to nematodes). On the contrary, 292 genes have an opposite expression pattern between both clones. This subset may contain candidate factors involved in the successful compatible interaction between RKN and *Prunus*. Indeed, RKNs are known to reprogram host cells for their own benefit acting on susceptibility factors. Among the 118 genes that are upregulated in the S clone and downregulated in the R accession, we found 16 genes related to transport and 10 genes coding for DNA-binding proteins (*e.g.* putative transcription factors) according to the functional annotation obtained from GDR **(Figure S4, Table S2)**. On the other hand, among the 174 genes that are upregulated in the R accession and downregulated in the S accession, we found multiple genes related to plant immunity, including NLR, receptor Kinase, or pathogenesis-related protein **(Figure S4, Table S3)**. Furthermore, 1922 and 1558 genes are up and downregulated (R UP and R DOWN), exclusively in the R accession while 460 and 352 genes are up and downregulated (S UP and S DOWN), exclusively in the S accession. After normalizing for the total number of genes in each data set, the S DOWN subset contained a significantly lower proportion of kinase-encoding genes compared to the 3 other subsets (2% vs. 6.4%-8.3%; χ² test; *p-value*< 4.8x10^-4^). On the contrary, 20 % of the genes in the S DOWN dataset are related to transcription factors, a percentage more than 6 times higher than the other subsets (χ² test; *p-value*< 5.3x10^-21^) **(Table S4).** A higher proportion of kinase and transporter encoding-genes are found in the S UP dataset. In the resistant accession, R UP and R DOWN display similar ratio of kinase or transcription factors, however NLR, ribosomal proteins, calcium-related genes, or WRKY are enriched while transporters are depleted compared to the R DOWN subset (**Table S4)**. Taken together, these results indicate that RKNs trigger moderate plant response during the compatible interaction, reflecting their ability to escape plant immunity, while Ma trigger massive response, even in the early steps of the interaction.

**Figure 3:**
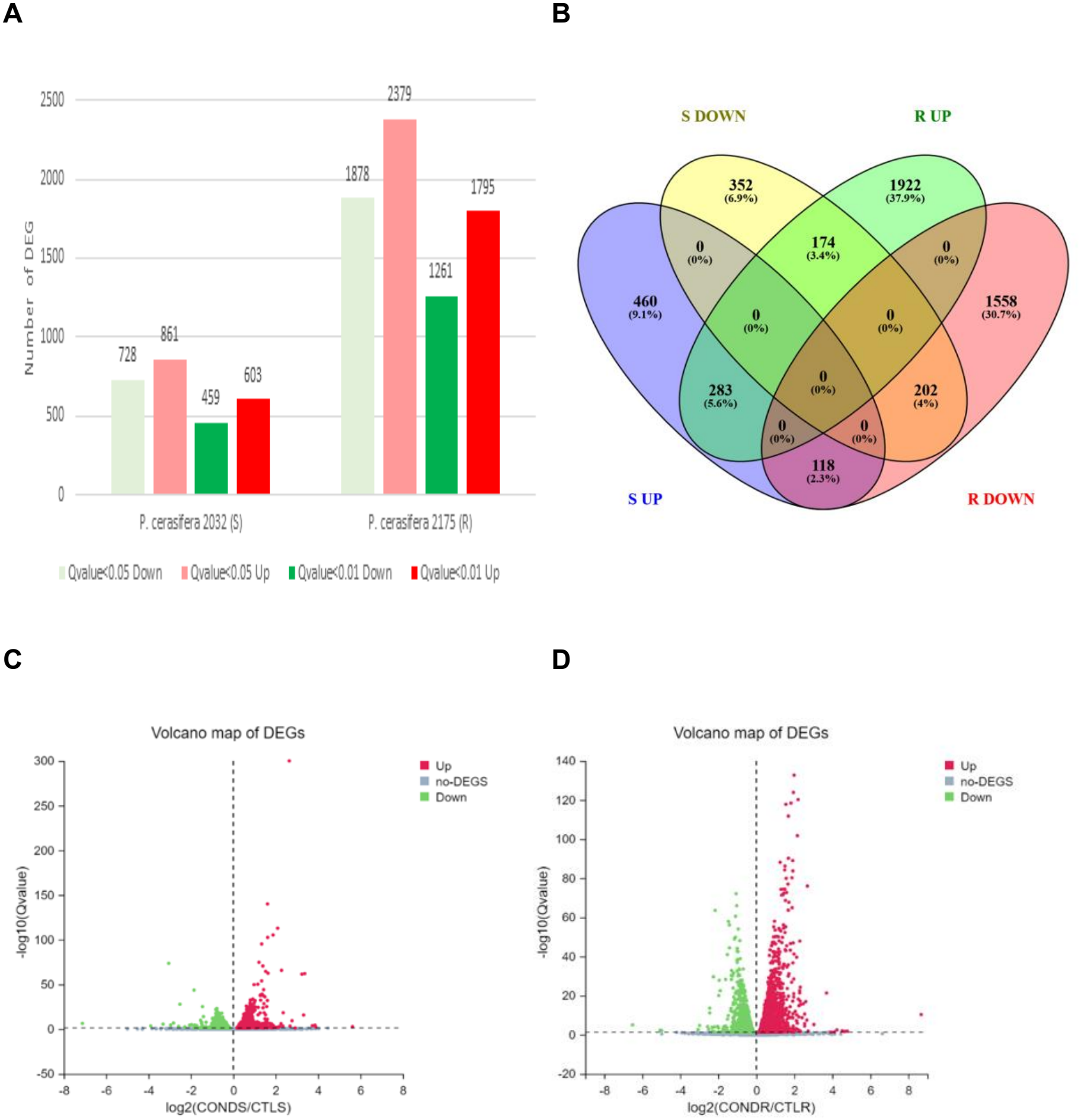
Number and distribution of DEG (up and down regulated) in *P. cerasifera* ‘P2032’ and *P. cerasifera* ‘P2175’. **(A)** DEG number at two different Qvalues (Qvalue<0.05 and <0.01). **(B)** DEG numbers found in the datasets upregulated in the resistant accession (R UP), in the susceptible accession (S UP) or downregulated in the respective accession (R DOWN, S DOWN). Visualization produced using Venny 2.1 **(C)** and **(D)** Distribution of DEG (|log2(ratio)| >0; Qvalue <0.05) in *P. cerasifera* ‘P2032’ **(C)** and *P. cerasifera* ‘P2175’ **(D).** The X-axis represents the fold change of the difference after conversion to log2, and the Y-axis represents the significance value after conversion to-log10. Red represents up regulated genes, green represents down regulated genes, and gray represents non-DEG.

### Ma-mediated response involves multiple key immune factors and multigenic gene families, including subtilases and laccases

We investigated some of the key components of plant immunity among DEGs. Differentially expressed (DE) NLR genes were found in both accessions. Whereas 15 NLRs genes were differentially expressed in S P2032, 40 NLRs were detected in the resistant accession **(Figure 4A)**. By looking at NLR sub-family distribution, we found a higher number of DE TNLs and RNLs (helper NLRs) genes, which are also more strongly upregulated. A total of 20 TNL genes were significantly differentially expressed. The *Ma* gene was only faintly upregulated in the R P2175, (Log2(FC)=0.23; Qvalue= 0.00297). 80% of DE TNLs are located on chromosome 8 while this chromosome contains 36 % of the peach TNL. Besides, the large majority of RNL were significantly upregulated including the *ADR1* ortholog gene (PRUPE_1G389500) and most NRG1-like gene that clustered on the chromosome 7 (PRUPE_7G139100, PRUPE_7G139200, PRUPE_7G138900, PRUPE_7G138700, PRUPE_7G140400, PRUPE_7G138500, PRUPE_7G139600). Similarly, other downstream signaling components of the NLR pathway are also upregulated in the R accession while none of them are differentially expressed in the susceptible plum. Indeed, *Prunus* orthologs of the components of the lipase complex *EDS1*, *PAD4*, and *SAG101* are slightly overexpressed. Additionally, orthologs of the transcription factors *SARD1* and *CBP60g*, which regulate genes involved in salicylic acid (SA) accumulation, were significantly upregulated **(Figure 4B)**. Similarly, numerous other transcription factors are upregulated including 23 WRKY proteins. We also identified diverse proteins linked to calcium among which some are involved in regulation of calcium influx (Ca^2+^) such as calcium-dependent protein kinases **(Figure 4C, Table S5)**. Overall, the Ma-mediated response involves some of the well-known co-factors of the TNL immunity ultimately leading to a vast NLR upregulation.

**Figure 4:**
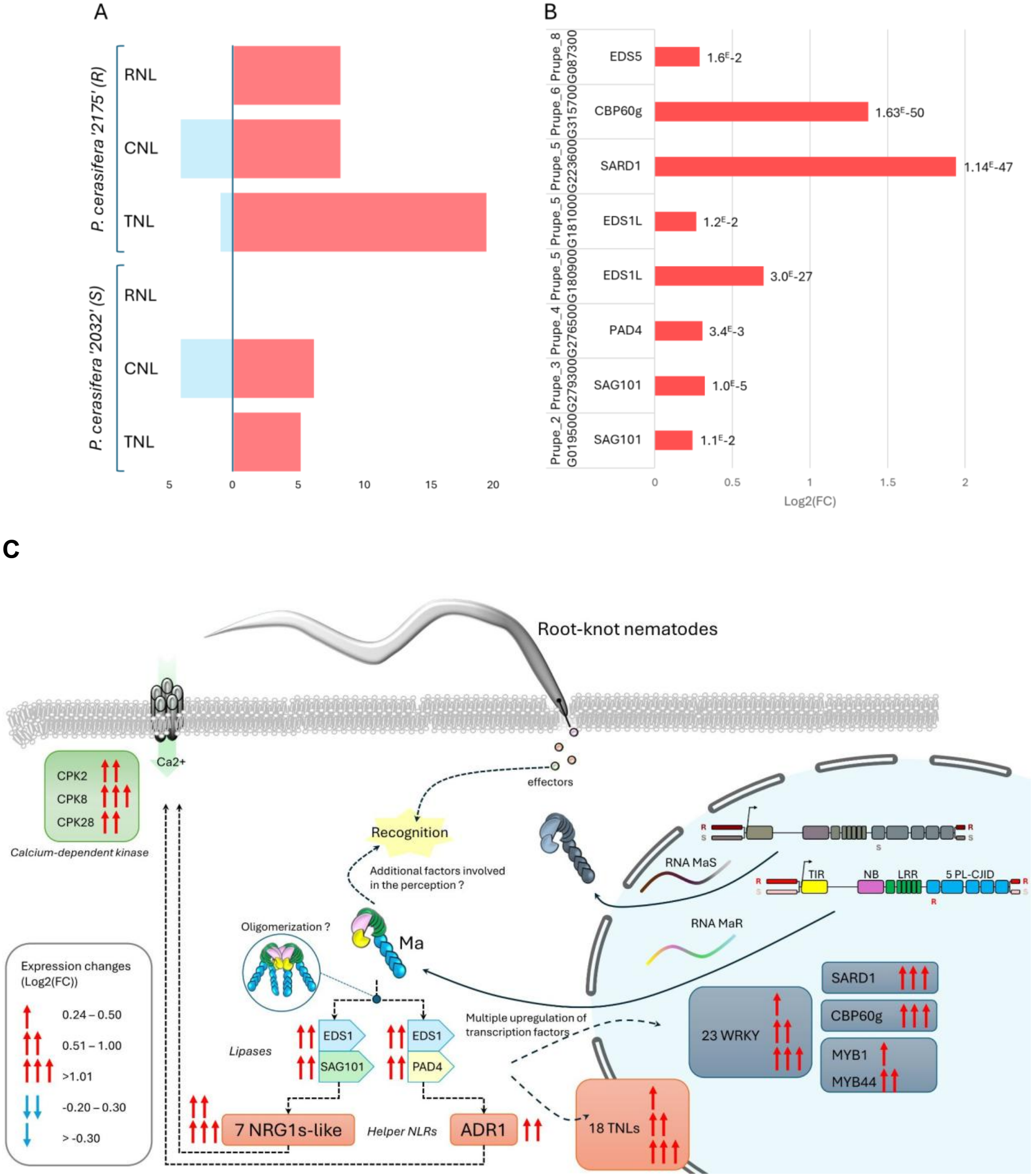
Components of the plant immunity that are differentially expressed in response to RKN. **A.** DE NLR includes CNL, TNL and RNL genes in both S & R *P. cerasifera* accessions (‘P2032’ and ‘P2175’, respectively). Gene numbers that are differentially expressed in response to RKN are shown on the horizontal X-axis. **B.** Downstream signaling components of the NLR pathway that are upregulated in the resistant *P. cerasifera* 2175 upon nematode infection. *Prunus* ortholog names are indicated on the side. Qvalues <0.05 are indicated on the right side. **C.** Schematic summary of the Ma-mediated response to RKN, including some DEG linked to plant immunity and detected in this study, according to the existing knowledge regarding the TNL pathway. The detailed list of DEG *Prunus* orthologs presented here is available in **Table S5**.

We assessed the abundance of Pfam domains that were detected among the DEG from both *Prunus* accessions. Following domains related to signal transduction, immunity or transport, we noticed 21 protein coding genes that contained multicopper oxidase domains and 18 genes coding for subtilase domains. Subtilases are involved in multiple physiological processes including the regulation of programmed cell death and recent studies highlighted their role in response to diverse pathogens (Reichardt et al. 2018; Truch et al. 2026). Therefore, we investigated the diversity of this large gene family and assigned *Prunus* subtilase sequences to reference subtilase sub-families defined in *Arabidopsis* (SBT1 to SBT6). We showed that while some subfamilies kept similar gene numbers between *P. persica* and *A. thaliana* (SBT4 and SBT6), and some underwent gene contraction/expansion **(Figure 5A)**. While SBT2 and SBT3 sub-families are more gene-rich in *A. thaliana*, SBT1 and SBT5 gene families are larger in *P. persica.* Indeed, the SBT1 sub-family is three times larger in *P. persica* with 30 sequences and two times larger for the SBT5 sub-family with 10 members. Interestingly, 15 out of 18 differentially expressed subtilases belong to SBT1 and SBT5 sub-families, making these two groups of sequences potential markers of the early response to RKN in *Prunus*. On the other hand, multicopper oxidase domains are found in four types of proteins: Laccase (LAC), L-ascorbate oxidase (AO), SKU5 Similar (SKS) and Low Phosphate Root (LPR). In our dataset, 16 laccase genes were differentially expressed, including five specifically in the resistant accession, eight specifically in the susceptible accession, and three differentialy expressed in both accessions. **(Figure 5B)**. Laccases are involved in lignin deposition and were classified according to their sequence and tissue expression (Berthet et al. 2012). Similarly, we assigned *Prunus* laccase sequences to the 7 reference laccase sub-families defined in *Arabidopsis.* Again, we found 2 subfamilies that expanded in *Prunus* compared to *Arabidopsis* (subfamilies 2 and 7) and where most of the DE laccases are included **(Figure 5B)**. However, no clear pattern of differential expression was detected between R and S accession regarding their distribution in the phylogeny. Overall, the observed expression modulation of both gene families sheds light on the reprogramming that occurs in plants during pathogen infection.

**Figure 5:**
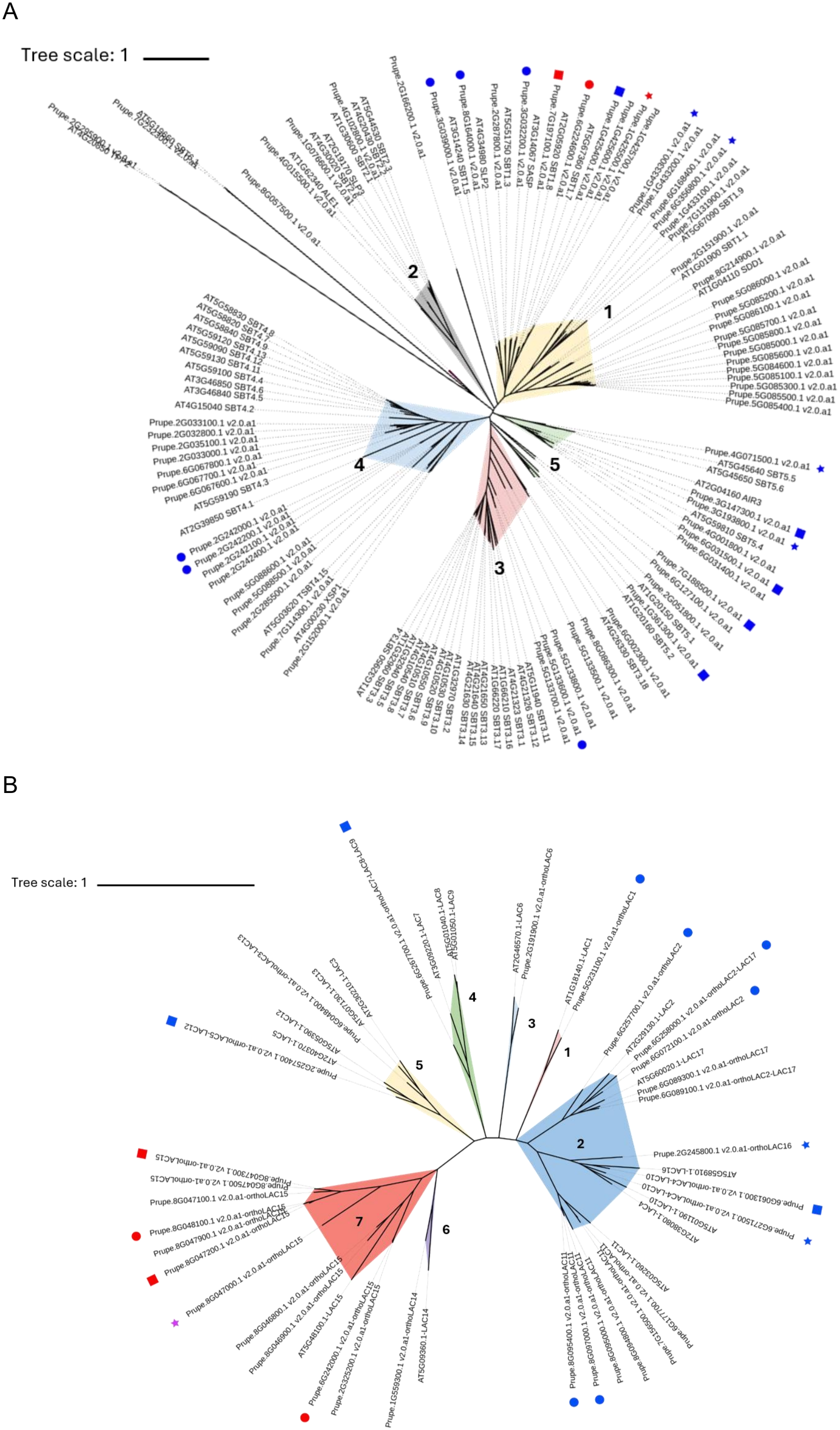
Phylogenetic trees positioning *A. thaliana* and *P. persica* subtilase and laccase sequences. The phylogenetic trees were reconstructed using the maximum likelihood method implemented in the PhyML program (v3.1/3.0 aLRT). Reliability for the internal branch was assessed using the aLRT test (SH-Like). Red and blue labels indicate up and downregulated genes, respectively, detected in this study, upon nematode infection. Circles, squares and stars indicate DEG in S, R or both *Prunus* accessions, respectively. Violet stars indicate genes that are inversely regulated in the R and S accession. **(A)** Phylogenetic tree representing 124 subtilase sequences from *A. thaliana* and *P. persica*. Subtilase sub-families (1 to 6) are colour coded and indicated. **(B)** Phylogenetic tree representing 48 Laccase sequences from *A. thaliana* and *P. persica*. Laccase sub-families (1 to 7) are colour coded and indicated.

## Discussion

The acquisition of functional data related to NLR encoding genes is essential to optimize management and deployment of disease resistances in crops. Determining how NLR coding sequences and their resulting structures define their functions will allow the prediction of effector recognition and the engineering of receptor domains (Li et al. 2026). In addition, knowledge on genetic background requirement will help predicting NLR functionality when introgressed in a particular variety. In this study, we initiated the functional analysis of the NLR receptor *Ma* by first analyzing the requirements of its structure for function and then by establishing the expression profile of *Prunus* carrying different *Ma* alleles in response to RKN infection.

Due to its large and strong resistance spectrum to RKN and its unique 5 PL-CJID structure among NLRs, *Ma* is a promising R gene for crops and is of major interest for plant immunity studies (Van Ghelder et al. 2018; Duval et al. 2019). Indeed, Ma features would likely provide crucial information for the engineering of NLR receptors and the development of novel resistance to plant disease. Considering that acquiring transgenic or gene-edited *Prunus* trees would be nearly impossible, using a hairy root method has proven to be remarkably efficient to obtain functional results (Bosselut et al. 2011; Claverie et al. 2011). Using an *in vitro* transgenic approach, we first demonstrated that modular cloning strategies could be successful to confer resistance in susceptible *P. cerasifera* accessions even in such difficult species to transform. Second, we showed that the Ma^P2175^ S coding sequence (Ma^P2175^ RSSR) is not sufficient to provide resistance when combined with the MaP2175 regulatory elements. Conversely, our results indicate that Ma^P2175^ R TIR-NB-LRR and 5 PL-CJID region is essential for function (Ma^P2175^ SRRS), even when transferred with the regulatory region of the susceptible allele. More specifically, we showed that Ma^P2175^ R TIR-NB-LRR is required for resistance. Unfortunately, we failed to produce Ma^P2175^ RRSR chimera hairy roots, preventing us to conclude about the requirement of the 5 PL-CJID region of the R allele in the resistance to *M. incognita*. As such large modifications would undoubtedly act on pathogen perception, immune signaling, or even global Ma protein stability, further point mutation analyses would be required to identify determinant abolishing resistance to *M. incognita*. Similarly, our results regarding truncated PL-CJID chimeras raised the question about a real loss of function of chimeric proteins or an elimination of recognized aberrant transcripts. Indeed, we only obtained susceptible phenotypes with no evidence for corresponding transcripts or we were not able to recover any transgenic roots. While engineering and swapping NLR domains can retain the receptor function and can even provide new recognition capacities (Kourelis et al. 2023; De La Concepcion et al. 2019; Förderer et al. 2022), it can also lead to autoactivation or absence of function (Bentham et al. 2023; Simon B. Saucet et al. 2021; Maidment et al. 2023; Białas et al. 2021). On one hand, the stability of Ma chimeric and truncated mRNA is questionable. On the other hand, considering that autoactive NLR can be deleterious to plant growth, modified versions of Ma with swapped or truncated domains may lead to arrest of growth and impossibility to recover transgenic roots (Zdrzałek et al. 2023). A strategy would be to test if such truncations trigger cell death in absence of nematode effector in transient assays in tobacco leaves. Within this scope, one possible first approach would be to determine whether or not the TIR domain only of Ma can trigger hypersensitive reactions. This could clarify if (i) the chimeric and truncated versions of Ma are non-functional or autoactive and (ii) downstream signaling components required for the Ma-mediated response are present in tobacco. The transfer of resistance to other crops or plant models is of interest for applied agronomic or scientific purposes. Previous attempts to transform crops (Tomato, (Van Ghelder et al. 2018)), or plant models (Arabidopsis, (personal communication)) with the Ma gene, which was effectively transcribed, failed to transfer RKN resistance in phylogenetically distant plants from *Prunus*. This known taxonomic restriction put the up and downstream component of the Ma-mediated resistance on show. Indeed, the perception of *M. incognita* presence by Ma remains an enigma as for the widely studied tomato NLR Mi1.2 (Milligan et al. 1998). An appealing hypothesis would be that Ma acts as a sensor NLR perceiving RKN effectors through its large 5 PL-CJID structure. Indeed, previous studies have shown that PL-CJID from other TNL models directly bind pathogen effectors (Ma et al. 2020; Martin et al. 2020; Rao et al. 2025). We know that most of the polymorphism among Ma alleles and orthologs is found in this 5 PL-CJID structure likely conferring some plasticity for putative protein interactions (Van Ghelder et al. 2018). As the TIR domains of N or RPS4, which are not exclusively involved in one role (effector recognition or heterodimerization and signal transduction), the PL-CJID domains may also have additional roles than pathogen perception (D. Zhang et al. 2026; Ahn et al. 2026). The weak upregulation of the *Ma* gene during the early stages of *RKN* infection, compared with the stronger transcriptional induction of several downstream immune components, is also an argument for a role of *Ma* in perception rather than activation which could require substantial transcript accumulation to initiate immune signaling. However, conversely to TIR domain of sensor TNLs that lack catalytic glutamate residue and/or aspartate from the BB-loop crucial for NADase activity and HR induction (Ahn et al. 2026), Ma contains these residues (E97 and D57). In addition, Ma is also endowed with a canonical Ploop sequence with a conserved K238 amino acid, crucial for oligomerization. The identification of Ma cognate effectors would facilitate Ma study and push further the development of genetics for RKN resistance. Numerous RKN effectors have been studied over the last few years (Reviewed in (Jagdale et al. 2021)). Turbo-ID-based proximity labeling approaches have been recently used to successfully identify transient and rare interactants of NLR (Y. Zhang et al. 2019, 2020). The identification of RKNs effector(s) recognized by Ma will enable a series of tests using transient expression in *Nicotiana benthamiana* leaves as well as stable expression in hairy root assay. However, in the absence of identified upstream signatures, effectors herein or modified guard proteins that can be perceived by Ma, the use of autoactive *Ma* mutated alleles in a model plant would be relevant to further understand the downstream signaling component involved in the Ma-mediated response.

In the resistant *Prunus* accession, *M. incognita* perception triggered the upregulation of some well-known downstream signaling components of the TNL pathway, while no similar response was observed in the susceptible *Prunus* accession. During the early stages of the plant-nematode interaction, Ma-mediated response led to the upregulation of lipases EDS1-PAD4-SAG101 and many helper NLR (NRG1-like and ADR1) orthologs suggesting conserved immediate downstream determinants (D. Zhang et al. 2026). Interestingly, these key players in plant immunity form complexes that, upon activation by TNL-catalyzed metabolites, modulate cytoplasmic Ca²⁺ levels and ultimately lead to cell death (Jacob et al. 2021). Strikingly, 14 TNL genes, located on the same chromosome (8), were simultaneously upregulated in response to RKN infection. Their coordinated expression likely contributed to an amplification of immune signaling, potentially enhancing SA-associated responses and HR-like and cell death. Although the sequence of events remains to be determined during the Ma-mediated pathway, this response leads to the upregulation of several pivotal factors highlighted in the most studied TNL models, N or RPS4. At another level, the well-known SARD1 and CBP60g transcription factors are strongly upregulated. At higher temperature, both factors are downregulated, which consequently impedes SA accumulation and so act on plant immunity. By over-expressing CBP60g, SA production and plant immunity are restored at high temperature (Kim et al. 2022). Unlike several other NLR-mediated resistance mechanisms (reviewed in (D. Zhang et al. 2026), Ma-mediated resistance is not thermo-sensitive, thus it would be interesting to assess whether or not Ma-mediated immunity could maintain SARD1 and CBP60g expression level and SA production at high temperature. In the context of global warming, deciphering Ma-mediated resistance is therefore of major importance. A cohort of WRKY transcription factors were also upregulated in the resistant *P. cerasifera*. For a long time, WRKY transcription factors have been associated with NLR and SA signaling pathways in response to biotic and abiotic stresses (Dong et al. 2003). Interestingly, WRKY TFs have been associated with the Laccase gene family (Yang et al. 2016; Badrunnesa et al. 2026). As laccases are involved in lignin deposition and the formation of mechanical barriers to pathogens, we can hypothesize that the Ma-mediated pathway activates TFs, such as WRKY, to modulate some of the laccase genes leading to lignin accumulation in the cell wall surrounding the nematode. Concurrently, subtilases, which can also regulate TFs (Serrano et al. 2016), could be involved in programmed cell death targeted by the nematode to become future feeding sites. As an obligatory endoparasite, *M. incognita* is likely to interrupt its life cycle at the juvenile stage 2.

Overall, our study provides new insights into the intriguing Ma-mediated resistance. Our functional analysis revealed the requirement of the large coding sequence of Ma in the resistance to RKN. Although the unusual five-domain PL-CJID region may contribute to RKN recognition, the downstream signaling pathway triggered by Ma seems to be in line with important key components of the TNL pathway. Nevertheless, the durability of the Ma-mediated resistance may rely on the combined contribution of PTI- and ETI-associated components, together with multigenic families such as subtilases and laccases.

## Author contributions

SBS: conceptualized the study, performed experiments and analyzed data regarding the functional study, and wrote the manuscript

JMB: performed molecular biology experiments, and contributed to the manuscript LO: produced *in vitro* plant material

AF: performed *in vitro* inoculation assays

CC: performed molecular biology experiments

DE: expertise in nematology, contributed to the manuscript

CVG: conceptualized the study, performed experiments and analyzed data regarding the transcriptomic study and wrote the manuscript

## Acknowledgements

S. B. Saucet has received the support of the European Union in the framework of the Marie-Curie FP7 COFUND People Programme through the award of an AgreenSkills+ fellowship (under grant agreement no. 609398) and from the European Union’s Horizon 2020 Marie Skłodowska-Curie Actions research and innovation programme under grant agreement no. 838478. The authors thank M. Youles and N. Patron from The Sainsbury Laboratory in Norwich for providing the Golden Gate cloning kit. RNA library preparation and sequencing were performed by the BGI platform (Hong Kong).

## Data availability

The 12 RNA sequencing raw data are available under the bioproject PRJNA823353 (SRA experiment numbers from SRX14733355 to SRX14733366) and the GEO accession number: GSE200155.

## Conflict of interest

The authors declare that they have no competing interests.

## Notes

### Competing Interest Statement

The authors have declared no competing interest.

