## Supplemental figures and tables for "*Functional Analysis and Transcriptional* Profiling of the Atypical Ma NLR Conferring Broad-Spectrum Resistance to Root-Knot Nematodes"

[*] Correspondence

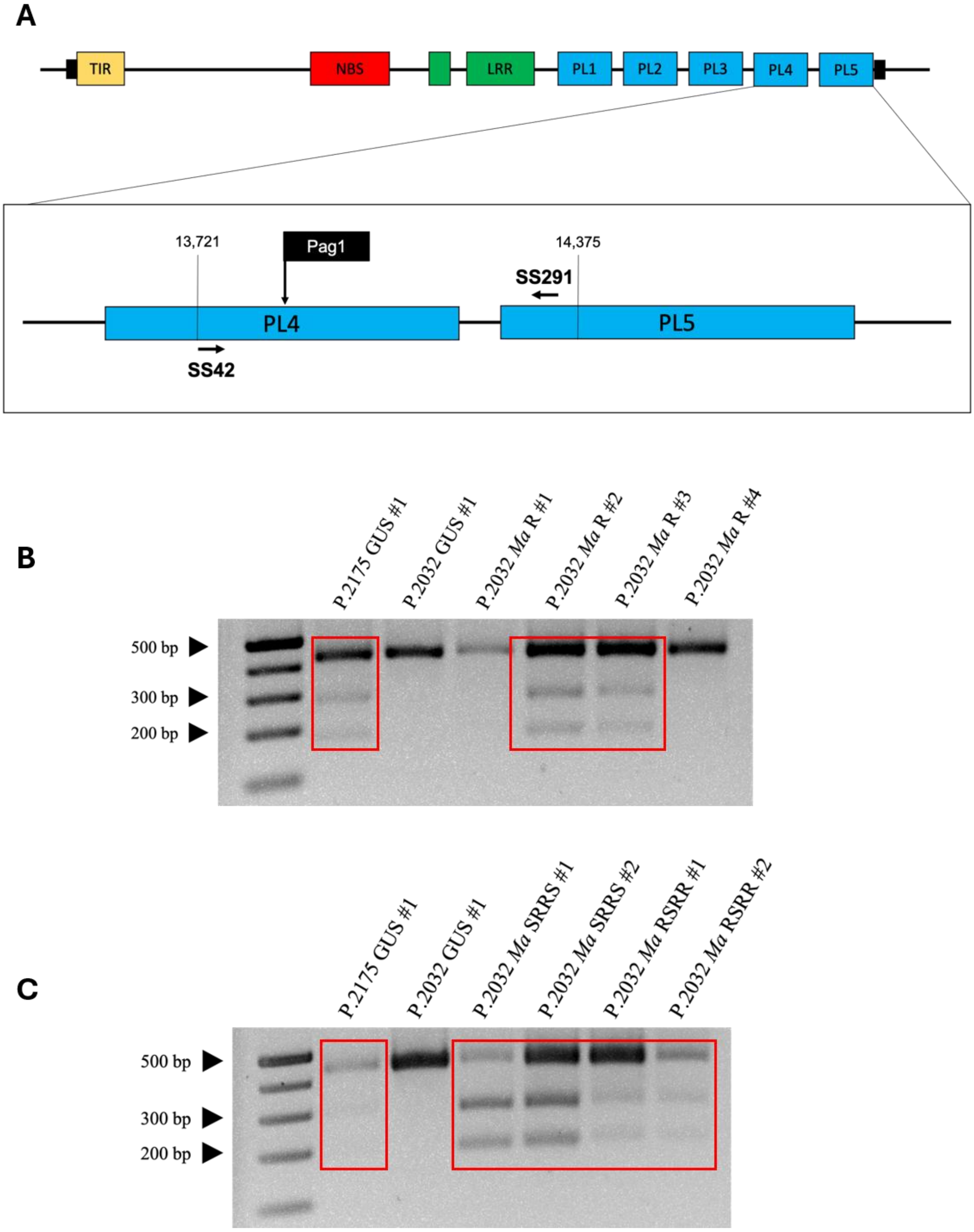


**Figure S1: Expression validation of the different constructs**
**A.** molecular marker used in Cleaved Amplified Polymorphic Sequences (CAPS) assay to validate the expression of the transgenes. SS42 and SS291 primers were used to amplify corresponding cDNA regions and the Pag1 restriction enzyme was used to validate the targeted sequence.The expected amplicon size on cDNA using SS42 and SS291 primers is 434 bp on uncleaved alleles. Two fragments of 160 bp and 274bp are expected on cleaved targeted alleles. PL stands for PL-CJID. **B**. Gel showing CAPS results produced from cDNA of transformed roots (control P2175 and P2032 with GUS and 4 different events of transformed roots for the P2032 Resistant line. The expected signal is clearly visible for the transformed roots #2 and #3. C. Gel showing the same analysis on P2032 MaSRRS and P2032 Ma RSRR transformed roots.

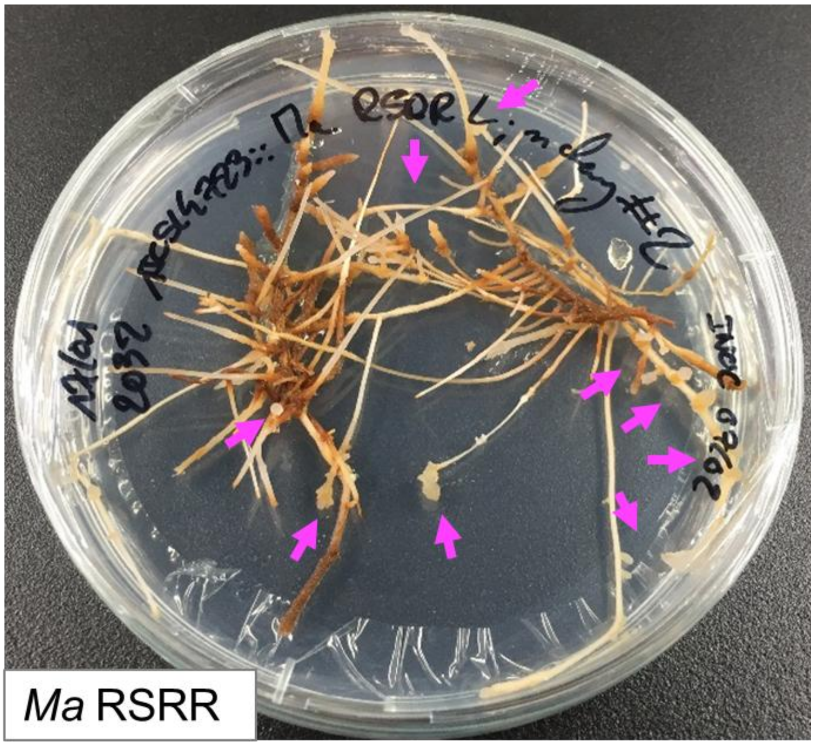


**Figure S2: Ma S absence of function partially lies in its TNL CDS.**
The chimera containing the pomotor, terminator and PL-CJID modules of the Resistant allele together with the TNL module of the susceptible allele ($Ma^{P2175}$ RSRR) failed to confer resistance to RKN. Arrows indicate galls produced by RKN.

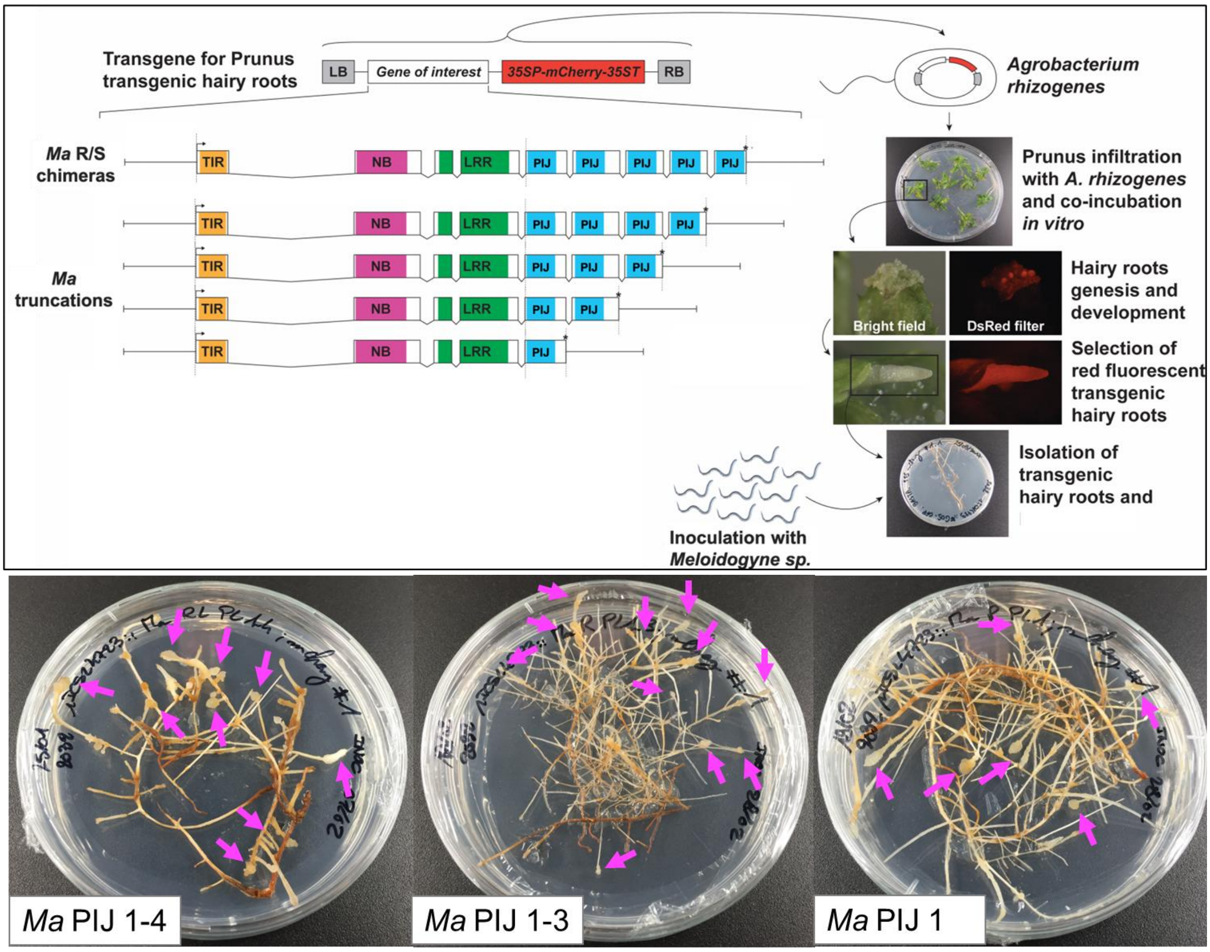


**Figure S3: Functional assessment of Ma PL-CJID truncated chimeras.**
Schematic representation of the nematode infection assay on hairy roots containing the PL-CJID truncated chimeras. Below phenotypes observed for PL-CJID 1 to 4, PL-CJID 1 to 3 and PL-CJID 1. Arrows indicate galls produced by RKN. No corresponding transcripts have been detected using RT-PCR.

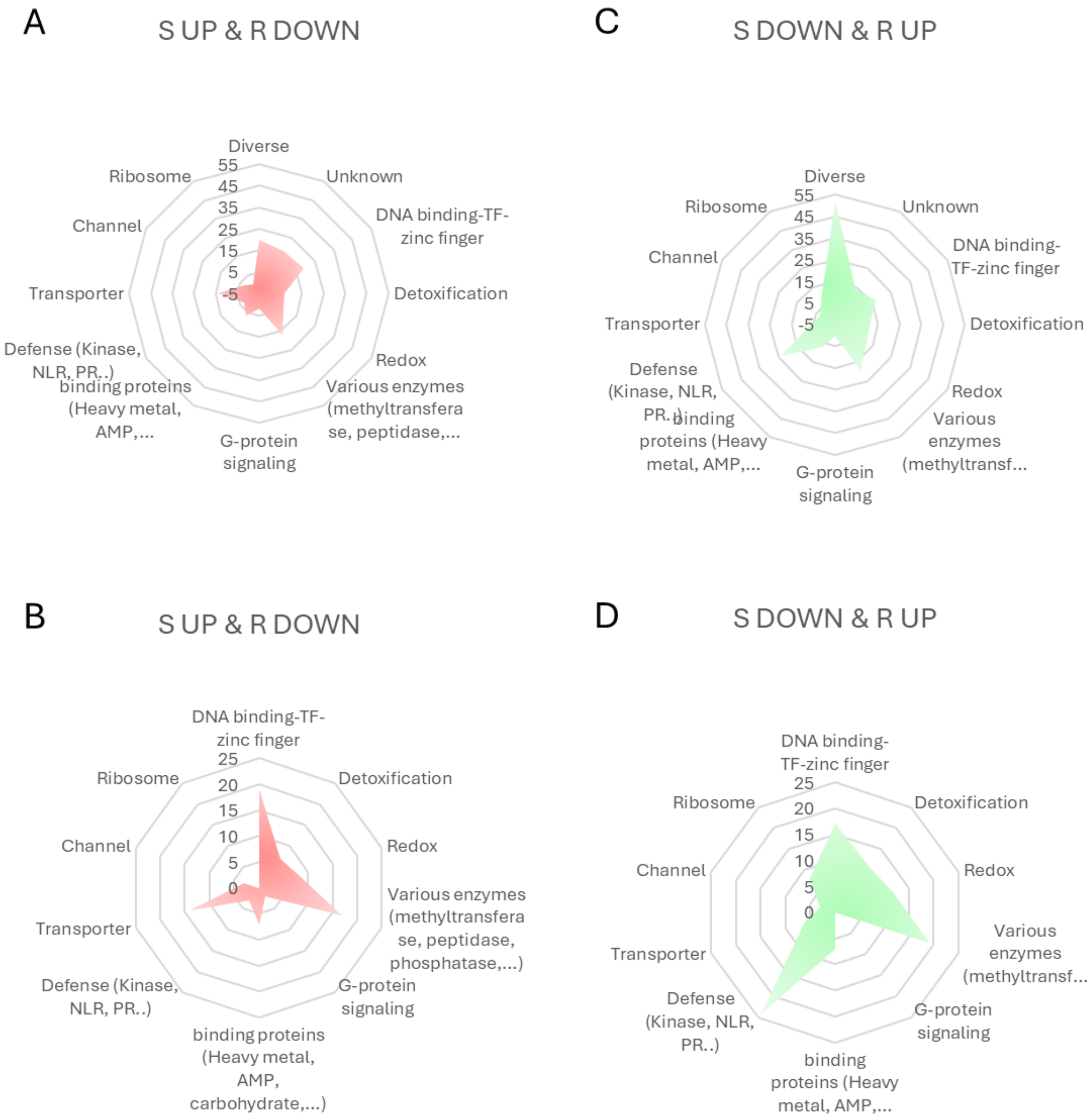


**Figure S4: characterisation of genes that are oppositely regulated between the resistant (R) and the susceptible (S) *P. cerasifera* accession in response to RKN.**

**(**A) and (B) show assignment of the 118 genes that are up-regulated in the S accession and down-regulated in the R accession. (C) and (D) show assignment of the 174 genes that are up-regulated in the R accession and down-regulated in the S accession. Data presented in B and D are the same data presented in A and C without unknown or diverse categories.

| Name | Forward / Reverse | Sequence |
| --- | --- | --- |
| **PL3F7** | Forward | CATAGGTGTGGGCTTCGTCTTATATATCT |
| **PL4F8** | Reverse | GTTTCACAATATAGCTGCTAGGCCTAC |
| **SS42** | Forward | GAGGTACAATAGAACCTCTC |
| **SS291** | Reverse | ATGCTTGAAGGGAAACATGA |
| **SS302** | Forward | TATTGTGGCCATTCTATCAA |
| **SS303** | Reverse | TCAAGCAATGACTCCACGTT |

**Table S1:** List of primers used in this study.

| Locus number | Functional annotation |
| --- | --- |
| 18783802 | cellulose synthase-like protein B4 |
| 18768537 | endochitinase 2 |
| 18766643 | arginine decarboxylase |
| 18783530 | cytochrome c1 |
| 18774479 | cytochrome P450 86A1 |
| 18789815 | cytochrome P450 86B1 |
| 18792808 | cytochrome P450 CYP749A22 |
| 18788281 | geraniol 8-hydroxylase |
| 18774343 | telomere repeat-binding protein 5 |
| 18772949 | non-specific lipid-transfer protein Cw18 |
| 18775985 | probable lysophospholipase BODYGUARD 3 |
| 18785239 | uncharacterized LOC18785239 |
| 18793316 | uncharacterized LOC18793316 |
| 18788447 | uncharacterized protein At5g65660 |
| 18775063 | heptahelical transmembrane protein 4 |
| 18786704 | mechanosensitive ion channel protein 10 |
| 18771632 | pyrophosphate-energized vacuolar membrane proton pump |
| 18785567 | RING-H2 finger protein ATL52 |
| 18776118 | RING-H2 finger protein ATL79 |
| 18767674 | uncharacterized LOC18767674 |
| 18770496 | uncharacterized LOC18770496 |
| 18772128 | uncharacterized LOC18772128 |
| 18777914 | uncharacterized LOC18777914 |
| 18768583 | metallothionein-like protein 4B |
| 18767895 | PHD finger protein At1g33420 |
| 18772210 | protein SODIUM POTASSIUM ROOT DEFECTIVE 1 |
| 18779696 | putative inactive cadmium/zinc-transporting ATPase HMA3 |
| 18793045 | zinc finger protein CONSTANS-LIKE 15 |
| 18773350 | uncharacterized LOC18773350 |
| 18791688 | homocysteine S-methyltransferase 3 |
| 18770151 | jasmonate O-methyltransferase |
| 18789239 | uncharacterized LOC18789239 |
| 18792141 | serine carboxypeptidase-like 45 |
| 18775323 | acid phosphatase 1 |
| 18783087 | inorganic pyrophosphatase 1 |
| 18791862 | LRR receptor-like serine/threonine-protein kinase ERECTA |
| 18772462 | phosphoenolpyruvate carboxylase kinase 1 |
| 18793221 | probable leucine-rich repeat receptor-like protein kinase At2g33170 |
| 18769799 | protein phosphatase 2C 56 |
| 18769367 | alpha-aminoadipic semialdehyde synthase |
| 18767441 | peroxidase 10 |
| 18786174 | peroxidase 4 |
| 18771981 | peroxidase A2 |
| 18769318 | SPX domain-containing protein 1 |

| | |
| --- | --- |
| 18768441 | splicing factor 3B subunit 4 |
| 18791774 | isoamylase 3, chloroplastic |
| 18789383 | PLASMODESMATA CALLOSE-BINDING PROTEIN 3 |
| 18782038 | UDP-glycosyltransferase 71A16 |
| 18770760 | UDP-glycosyltransferase 73C6 |
| 18781932 | UDP-glycosyltransferase 82A1 |
| 18770097 | nuclear transcription factor Y subunit A-10 |
| 18793441 | protein ODORANT1 |
| 18779911 | transcription factor bHLH112 |
| 18769105 | transcription factor bHLH68 |
| 18773813 | transcription factor MYB59 |
| 18790310 | transcription factor MYB62 |
| 18779022 | transcription factor TCP2 |
| 18773009 | transcription factor UNE12 |
| 18781079 | transcription repressor MYB6 |
| 18769658 | scarecrow-like protein 15 |
| 18789438 | 3-ketoacyl-CoA synthase 20 |
| 18784694 | glycerol-3-phosphate acyltransferase 5 |
| 18785057 | probable glycerol-3-phosphate acyltransferase 8 |
| 109946536 | VQ motif-containing protein 20-like |
| 18782837 | ABC transporter B family member 15 |
| 18784743 | ABC transporter C family member 10 |
| 18772598 | ABC transporter G family member 20 |
| 18787970 | ABC transporter G family member 25 |
| 18785049 | ABC transporter G family member 6 |
| 18774692 | aquaporin PIP2-2 |
| 18779227 | CSC1-like protein ERD4 |
| 18770055 | cyclic nucleotide-gated ion channel 1 |
| 18784031 | mitochondrial arginine transporter BAC2 |
| 18790844 | phosphate transporter PHO1 |
| 18792574 | protein NRT1/ PTR FAMILY 4.3 |
| 18776074 | putative polyol transporter 1 |
| 18784622 | putative sodium-coupled neutral amino acid transporter 7 |
| 18780397 | tonoplast dicarboxylate transporter |
| 18767957 | vacuolar iron transporter homolog 4 |
| 18784884 | uncharacterized LOC18784884 |
| 18792809 | E3 ubiquitin-protein ligase RHA2A |
| 18780418 | probable ubiquitin-conjugating enzyme E2 24 |
| 18790919 | U-box domain-containing protein 6 |
| 18770976 | ACT domain-containing protein ACR10 |
| 18793106 | BTB/POZ domain-containing protein At4g08455 |
| 109950142 | cysteine-rich and transmembrane domain-containing protein A-like |
| 18789656 | desiccation-related protein PCC13-62 |
| 18776254 | expansin-like B1 |
| 18766251 | FAD-dependent urate hydroxylase |
| 18767176 | FAD-dependent urate hydroxylase |

| | |
|---|---|
| 18773024 | floral homeotic protein APETALA 2 |
| 18793304 | GEM-like protein 5 |
| 109947728 | glutaredoxin-C6-like |
| 18789973 | heterogeneous nuclear ribonucleoprotein A2 homolog 1 |
| 18772834 | L-ascorbate oxidase |
| 18767174 | long chain acyl-CoA synthetase 2 |
| 18788819 | mediator of RNA polymerase II transcription subunit 33A |
| 18776049 | methionine gamma-lyase |
| 18788656 | omega-hydroxypalmitate O-feruloyl transferase |
| 18769349 | probable acyl-activating enzyme 1, peroxisomal |
| 18788895 | probable nucleoredoxin 2 |
| 109947909 | protein DJ-1 homolog D-like |
| 109947911 | protein DJ-1 homolog D-like |
| 109948158 | protein DJ-1 homolog D-like |
| 18775109 | protein FAF-like, chloroplastic |
| 18768028 | protein GIGANTEA |
| 18774826 | protein indeterminate-domain 9 |
| 18778527 | protein PAT1 homolog 1 |
| 18770935 | protein SMAX1-LIKE 3 |
| 18793161 | protein SULFUR DEFICIENCY-INDUCED 2 |
| 18768529 | protein TIME FOR COFFEE |
| 18785697 | protein TSS |
| 109947317 | uncharacterized LOC109947317 |
| 18780905 | uncharacterized LOC18780905 |
| 18784497 | uncharacterized LOC18784497 |
| 18786856 | uncharacterized LOC18786856 |
| 18791036 | uncharacterized LOC18791036 |
| 109950432 | vinorine synthase-like |

**Table S2:** 118 genes that are up-regulated in the susceptible *P. cerasifera* and down-regulated in the resistant *P. cerasifera* in response to RKN.

| Locus number | Functional annotation |
| --- | --- |
| 18788179 | ATP synthase subunit b', chloroplastic |
| 18774233 | asparagine synthetase [glutamine-hydrolyzing] |
| 18779605 | calmodulin-7 |
| 18793083 | MACPF domain-containing protein At1g14780 |
| 18789706 | cytochrome P450 82C4 |
| 18771703 | cytochrome P450 84A1 |
| 18791316 | cytochrome P450 CYP749A22 |
| 18787438 | zinc finger A20 and AN1 domain-containing stress-associated protein 8 |
| 18770985 | zinc finger Ran-binding domain-containing protein 2 |
| 18776649 | abscisic acid 8'-hydroxylase 1 |
| 18772948 | abscisic acid receptor PYL4 |
| 18784666 | abscisic acid receptor PYL4 |
| 18790846 | auxin-responsive protein IAA14 |
| 18793348 | auxin-responsive protein SAUR32 |
| 18780925 | uncharacterized LOC18780925 |
| 18787151 | uncharacterized LOC18787151 |
| 18788667 | uncharacterized LOC18788667 |
| 18781434 | heavy metal-associated isoprenylated plant protein 28 |
| 18774828 | heavy metal-associated isoprenylated plant protein 47 |
| 18779025 | metal tolerance protein 10 |
| 18793648 | metal transporter Nramp5 |
| 18773737 | metallothionein-like protein type 2 |
| 18793501 | mitochondrial uncoupling protein 5 |
| 18777938 | disease resistance protein RPM1 |
| 18790018 | aspartyl protease AED3 |
| 18781949 | AAA-ATPase At3g28580 |
| 18788557 | G-type lectin S-receptor-like serine/threonine-protein kinase At1g34300 |
| 109949853 | G-type lectin S-receptor-like serine/threonine-protein kinase LECRK3 |
| 18791135 | probable leucine-rich repeat receptor-like protein kinase At1g68400 |
| 18780636 | probable leucine-rich repeat receptor-like serine/threonine-protein kinase At3g14840 |
| 18780929 | probable leucine-rich repeat receptor-like serine/threonine-protein kinase At3g14840 |
| 18783569 | probable LRR receptor-like serine/threonine-protein kinase At1g05700 |
| 18778976 | probable LRR receptor-like serine/threonine-protein kinase At1g56130 |
| 18786524 | probable LRR receptor-like serine/threonine-protein kinase At3g47570 |
| 18767311 | probable LRR receptor-like serine/threonine-protein kinase At4g36180 |
| 18771747 | probable L-type lectin-domain containing receptor kinase S.5 |
| 18769928 | probable protein phosphatase 2C 68 |
| 18786422 | PTI1-like tyrosine-protein kinase At3g15890 |
| 18791655 | putative receptor protein kinase ZmPK1 |
| 18774226 | receptor-like protein kinase FERONIA |
| 18769067 | serine/threonine-protein kinase RIPK |
| 18779778 | uncharacterized LOC18779778 |

| | |
|---|---|
| 18781867 | uncharacterized LOC18781867 |
| 18786837 | ferric reduction oxidase 2 |
| 18787637 | ferric reduction oxidase 4 |
| 18772442 | feruloyl CoA ortho-hydroxylase 1 |
| 18778908 | feruloyl CoA ortho-hydroxylase 1 |
| 18775172 | isoleucine N-monooxygenase 2 |
| 18768228 | L-ascorbate oxidase homolog |
| 18781420 | probable NAD(P)H dehydrogenase (quinone) FQR1-like 1 |
| 18780523 | berberine bridge enzyme-like 7 |
| 18778487 | beta-amyrin 28-oxidase |
| 18785336 | 40S ribosomal protein S15a-1 |
| 18769604 | 40S ribosomal protein S28 |
| 18774284 | 60S ribosomal protein L26-1 |
| 18788084 | 60S ribosomal protein L26-1 |
| 18788978 | 60S ribosomal protein L27a-3 |
| 18771674 | 60S ribosomal protein L31 |
| 18783322 | 60S ribosomal protein L34 |
| 18772383 | 60S ribosomal protein L36-2 |
| 18783781 | 60S ribosomal protein L37-3 |
| 18793282 | probable xyloglucan endotransglucosylase/hydrolase protein 23 |
| 18773423 | beta-glucosidase 12 |
| 18769662 | heat stress transcription factor B-1 |
| 18789355 | probable WRKY transcription factor 7 |
| 18788771 | ethylene-responsive transcription factor ERF012 |
| 18792466 | ethylene-responsive transcription factor ERF021 |
| 18771957 | ethylene-responsive transcription factor RAP2-11 |
| 18771969 | glutathione S-transferase U8 |
| 18792583 | glutathione transferase GST 23 |
| 18790787 | vinorine synthase |
| 109949022 | vinorine synthase-like |
| 18767656 | UDP-glucose flavonoid 3-O-glucosyltransferase 7 |
| 18768265 | UDP-glucose flavonoid 3-O-glucosyltransferase 7 |
| 18775123 | UDP-glycosyltransferase 88B1 |
| 18789654 | UDP-glycosyltransferase 91C1 |
| 18770233 | uncharacterized acetyltransferase At3g50280 |
| 18781458 | ammonium transporter 3 member 1 |
| 18778375 | fe(2+) transport protein 1 |
| 18768185 | potassium transporter 5 |
| 18789763 | 14-3-3-like protein GF14 kappa |
| 109948540 | BAHD acyltransferase At5g47980-like |
| 18776233 | cinnamoyl-CoA reductase 1 |
| 109946320 | classical arabinogalactan protein 9 |
| 18789064 | defensin Ec-AMP-D2 |
| 18781304 | DNA-directed RNA polymerases II, IV and V subunit 12 |
| 18791591 | early light-induced protein 1, chloroplastic |
| 18769697 | EIN3-binding F-box protein 1 |

| | |
|---|---|
| 109946235 | elicitor-responsive protein 3-like |
| 18776938 | elongation factor 1-beta 2 |
| 18766816 | expansin-like A2 |
| 109948408 | extensin-like |
| 18770130 | fasciclin-like arabinogalactan protein 13 |
| 18782338 | fasciclin-like arabinogalactan protein 2 |
| 18773711 | F-box protein At2g39490 |
| 18776282 | germin-like protein subfamily T member 2 |
| 18775357 | GPI-anchored protein LLG1 |
| 18767031 | GTP-binding protein SAR1A |
| 18770120 | heat shock 70 kDa protein 18 |
| 18773532 | heat shock protein 90-2 |
| 18774105 | high mobility group B protein 1 |
| 18770435 | high mobility group B protein 2 |
| 18787026 | histone H4 |
| 18776461 | hypersensitive-induced response protein 1 |
| 18790353 | MADS-box protein SVP |
| 18788803 | MADS-box transcription factor 23 |
| 18790066 | major allergen Pru ar 1 |
| 18790062 | major allergen Pru av 1 |
| 18790331 | major allergen Pru av 1 |
| 18775148 | mediator of RNA polymerase II transcription subunit 15a |
| 18776040 | mitogen-activated protein kinase kinase 9 |
| 18791536 | NDR1/HIN1-like protein 2 |
| 18790379 | nicotianamine synthase |
| 18782276 | nitrile-specifier protein 5 |
| 18783652 | nudix hydrolase 2 |
| 18785350 | pectinesterase 2 |
| 18785009 | peptide methionine sulfoxide reductase A1 |
| 18774423 | peptide-N(4)-(N-acetyl-beta-glucosaminyl)asparagine amidase |
| 18790974 | peroxidase 24 |
| 18776271 | plant intracellular Ras-group-related LRR protein 5 |
| 18791052 | plasma membrane ATPase 4 |
| 18790741 | pleiotropic drug resistance protein 3 |
| 18782873 | polyvinylalcohol dehydrogenase |
| 18793921 | probable alkaline/neutral invertase B |
| 18771245 | probable calcium-binding protein CML36 |
| 18777714 | probable copper-transporting ATPase HMA5 |
| 18775064 | probable glutathione S-transferase |
| 18793511 | probable glutathione S-transferase |
| 18783117 | protein C2-DOMAIN ABA-RELATED 4 |
| 18786629 | protein DETOXIFICATION 43 |
| 18789063 | protein EXORDIUM |
| 18793137 | protein EXORDIUM |
| 18772491 | protein IRX15-LIKE |
| 18770987 | protein MIZU-KUSSEI 1 |

| | |
|---|---|
| 18767865 | protein PLANT CADMIUM RESISTANCE 2 |
| 18788271 | protein PPLZ02 |
| 18771700 | protein RALF-like 34 |
| 18793321 | protein SIEVE ELEMENT OCCLUSION B |
| 18773174 | protein SRC2 |
| 18790181 | protein SRC2 |
| 18768062 | putative quinone-oxidoreductase homolog, chloroplastic |
| 18772546 | pyrophosphate-energized vacuolar membrane proton pump 1 |
| 18774948 | rhicadhesin receptor |
| 18783283 | rhodanese-like domain-containing protein 19, mitochondrial |
| 18775020 | S-adenosylmethionine synthase 2 |
| 18768314 | signal recognition particle 43 kDa protein, chloroplastic |
| 18778519 | spermidine coumaroyl-CoA acyltransferase |
| 18767485 | squalene monooxygenase |
| 18792039 | sulfate transporter 3.1 |
| 18767141 | transcription factor bHLH25 |
| 18792032 | transcription factor bHLH35 |
| 18773870 | transcription factor FER-LIKE IRON DEFICIENCY-INDUCED TRANSCRIPTION FACTOR |
| 18777669 | transcription termination factor 4, mitochondrial |
| 18772667 | tropinone reductase homolog At1g07440 |
| 18770172 | ubiquitin-NEDD8-like protein RUB2 |
| 18783632 | UDP-arabinose 4-epimerase 1 |
| 18766756 | uncharacterized LOC18766756 |
| 18768409 | uncharacterized LOC18768409 |
| 18773337 | uncharacterized LOC18773337 |
| 18774717 | uncharacterized LOC18774717 |
| 18775135 | uncharacterized LOC18775135 |
| 18776592 | uncharacterized LOC18776592 |
| 18777449 | uncharacterized LOC18777449 |
| 18778012 | uncharacterized LOC18778012 |
| 18781128 | uncharacterized LOC18781128 |
| 18786566 | uncharacterized LOC18786566 |
| 18789122 | uncharacterized LOC18789122 |
| 18790477 | uncharacterized LOC18790477 |
| 18792597 | uncharacterized LOC18792597 |
| 18788192 | universal stress protein YxiE |
| 18789819 | UPF0496 protein 4 |
| 18772369 | vacuolar cation/proton exchanger 3 |
| 18782456 | xyloglucan endotransglucosylase/hydrolase 2 |
| 18783909 | xyloglucan endotransglucosylase/hydrolase 2 |

**Table S3:** 174 genes that are up-regulated in the resistant *P. cerasifera* and down-regulated in the susceptible *P. cerasifera* in response to RKN.

| | R UP % | R DOWN % | S UP % | S DOWN % |
|---|---|---|---|---|
| kinase | 7.80 | 6.35 | 8.26 | 1.99 |
| transcription factor | 2.19 | 2.82 | 3.04 | 20.17 |
| Zinc finger | 5.20 | 6.80 | 5.00 | 3.98 |
| transporter | 2.19 | 4.11 | 7.17 | 3.41 |
| NLR | 1.72 | 0.26 | 2.17 | 0.57 |
| Ribosomal protein | 5.62 | 0.64 | 0.43 | 1.42 |
| Heavy metal | 0.57 | 0.39 | 0.65 | 0.28 |
| Calcium | 2.24 | 0.83 | 1.09 | 1.42 |
| \|-Calmodulin | 0.36 | 0.06 | 0.65 | 0.00 |
| cytochrome P450 | 1.20 | 1.41 | 0.65 | 2.84 |
| Thiredoxin | 1.61 | 1.03 | 1.30 | 2.56 |
| peptidase | 1.93 | 2.57 | 1.30 | 2.84 |
| glycoside hydrolase | 1.87 | 1.60 | 3.26 | 2.84 |
| methyltransferase | 0.99 | 1.09 | 0.65 | 0.28 |
| dehydrogenase | 2.03 | 1.54 | 1.96 | 2.56 |
| ubiquitin | 1.20 | 1.03 | 0.43 | 0.85 |
| Glycosyltransferase | 0.83 | 2.12 | 0.87 | 2.27 |
| GTPase | 0.73 | 0.32 | 1.09 | 0.85 |
| ATPase | 2.29 | 2.18 | 2.83 | 1.14 |
| Peroxidase | 0.68 | 0.45 | 1.09 | 0.85 |
| Mitochondrial carrier | 0.47 | 0.13 | 0.00 | 0.57 |
| DNA-binding | 2.65 | 3.27 | 3.91 | 2.56 |
| copper | 0.42 | 0.32 | 0.65 | 1.99 |
| iron | 1.51 | 1.86 | 0.87 | 1.70 |
| phosphatase | 1.77 | 2.31 | 2.83 | 0.85 |
| Synaptotagmin-like Mitochondrial lipid-binding Proteins (SMP) | 0.78 | 0.51 | 1.09 | 0.28 |
| pectin | 0.62 | 0.45 | 1.09 | 0.85 |
| AUX/IAA | 0.21 | 0.45 | 0.87 | 0.00 |
| Pathogenesis-related protein | 0.05 | 0.00 | 0.00 | 0.00 |
| WRKY | 1.09 | 0.26 | 0.43 | 0.28 |

**Table S4:** Percentage of genes assigned to particular categories according to their functional annotation for each of the DEG subsets exclusively (not present in the other DEG subsets): Genes that are up regulated exclusively in the R accession (N=1922; R UP), down regulated in the R clone (N=1558; R DOWN), up regulated in the susceptible accession (N=460; S UP) and down regulated in the S accession (N=352; S DOWN)

| | | | | Resistant | | Susceptible | |
|---|---|---|---|---|---|---|---|
| NCBI ACCESSION | GDR ACCESSION | Orthologue of | Type | log2(FC) | Qvalue < 0.05 | log2(FC) | Qvalue < 0.05 |
| LOC18787385 | PRUPE_2G187200 | Beclin1 | Autophagy regulator | -0.2636 | 0.007684311 | NS | NS |
| LOC18781064 | PRUPE_4G213800 | CPK2 | Calcium-dependent kinase | 0.2946 | 4.56493E-05 | | |
| LOC18769191 | PRUPE_7G168400 | CPK28 | Calcium-dependent kinase | 0.3165 | 2.55156E-06 | | |
| LOC18771868 | PRUPE_7G064300 | CPK8 | Calcium-dependent kinase | 0.4699 | 3.09345E-12 | | |
| LOC18773532 | PRUPE_6G028600 | HSP90 | chaperone | 0.3086 | 4.28E-05 | -0.1970 | 0.019930224 |
| LOC18792116 | PRUPE_1G389500 | ADR1 | helper NLR | 0.6893 | 2.78007E-15 | NS | NS |
| LOC18771299 | PRUPE_7G139600 | NRG1-like | helper NLR | 0.2947 | 1.05646E-05 | NS | NS |
| LOC18770831 | PRUPE_7G138500 | NRG1-like | helper NLR | 0.7245 | 5.4066E-09 | NS | NS |
| LOC18771179 | PRUPE_7G140400 | NRG1-like | helper NLR | 0.9153 | 1.26187E-05 | NS | NS |
| LOC18769989 | PRUPE_7G138700 | NRG1-like | helper NLR | 0.9684 | 0.036946361 | NS | NS |

| | | | | | | | |
|---|---|---|---|---|---|---|---|
| LOC18771298 | PRUPE_7G138900 | NRG1-like | helper NLR | 1.0400 | 3.41455E-19 | NS | NS |
| LOC18769954 | PRUPE_7G139200 | NRG1-like | helper NLR | 1.0639 | 0.000443944 | NS | NS |
| LOC18770535 | PRUPE_7G139100 | NRG1-like | helper NLR | 1.3963 | 0.00011604 | NS | NS |
| LOC18776030 | Prupe_5G181000 | EDS1L | Lipase | 0.2686 | 0.012107649 | NS | NS |
| LOC18777503 | Prupe_5G180900 | EDS1L | Lipase | 0.7024 | 3.03E-27 | NS | NS |
| LOC18778379 | Prupe_4G276500 | PAD4 | Lipase | 0.3072 | 0.003433986 | NS | NS |
| LOC18787270 | Prupe_2G019500 | SAG101 | Lipase | 0.2447 | 0.010556869 | NS | NS |
| LOC18784052 | Prupe_3G279300 | SAG101 | Lipase | 0.3230 | 1.03E-05 | 0.1897 | 0.027899156 |
| LOC18778649 | PRUPE_4G051500 | NSL1 | negative regulator of immunity | 0.9407 | 5.00705E-34 | NS | NS |
| LOC18770415 | PRUPE_7G065400 | Ma | NLR | 0.2268 | 0.002966224 | NS | NS |
| LOC18772726 | PRUPE_6G091700 | MPK3 | serin threonin kinase | 0.9249 | 5.16505E-48 | | |
| LOC18787326 | PRUPE_2G156700 | CSN1 | signalosome COP9 | -0.1919 | 0.040284547 | NS | NS |

| | | | | | | | |
|---|---|---|---|---|---|---|---|
| LOC18772036 | Prupe_6G315700 | CBP60g | Transcription factor | 1.3751 | 1.63E-50 | NS | NS |
| LOC18772814 | PRUPE_6G267600 | MYB1 | Transcription factor | 0.4381 | 0.026429687 | NS | NS |
| LOC18793580 | PRUPE_1G430000 | MYB44 | Transcription factor | 0.8516 | 5.68217E-48 | | |
| LOC18776919 | Prupe_5G223600 | SARD1 | Transcription factor | 1.9398 | 1.14E-47 | NS | NS |
| LOC18776484 | PRUPE_5G117000 | WRKY 53 | Transcription factor | 1.8228 | 3.7202E-119 | | |
| LOC18784652 | PRUPE_2G264900 | WRKY 55 | Transcription factor | 1.7144 | 0.002012319 | | |
| LOC18786341 | PRUPE_2G185100 | WRKY 46 | Transcription factor | 1.7138 | 1.93597E-68 | | |
| LOC18789733 | PRUPE_1G393000 | WRKY 18 | Transcription factor | 1.5080 | 5.62312E-87 | | |
| LOC18774779 | PRUPE_6G169700 | WRKY 51 | Transcription factor | 1.3404 | 1.45615E-06 | | |
| LOC18785636 | PRUPE_2G307400 | WRKY 53 | Transcription factor | 1.2305 | 1.62331E-07 | | |
| LOC18782980 | PRUPE_3G098100 | WRKY 40 | Transcription factor | 1.2258 | 2.75103E-54 | | |
| LOC18772845 | PRUPE_6G286000 | WRKY 33 | Transcription factor | 1.1652 | 1.38711E-44 | | |

| | | | | | | | |
|---|---|---|---|---|---|---|---|
| LOC18787581 | PRUPE_2G265000 | WRKY 70 | Transcription factor | 0.8938 | 5.04806E-08 | | |
| LOC18772623 | PRUPE_6G046900 | WRKY 24 | Transcription factor | 0.7956 | 3.20224E-24 | | |
| LOC18789015 | PRUPE_1G114800 | WRKY 48 | Transcription factor | 0.7925 | 6.11776E-17 | | |
| LOC18788459 | PRUPE_1G459100 | WRKY 17 | Transcription factor | 0.6593 | 9.58793E-27 | | |
| LOC18786854 | PRUPE_2G231300 | WRKY 24 | Transcription factor | 0.6554 | 0.003295059 | | |
| LOC18774527 | PRUPE_6G295100 | WRKY 70 | Transcription factor | 0.6191 | 8.38905E-05 | | |
| LOC18776686 | PRUPE_5G187800 | WRKY 61 | Transcription factor | 0.5307 | 6.84473E-14 | | |
| LOC18789355 | PRUPE_1G431100 | WRKY 7 | Transcription factor | 0.5272 | 4.79E-11 | -0.2304 | 0.045144576 |
| LOC18785470 | PRUPE_2G177400 | WRKY 22 | Transcription factor | 0.5145 | 4.35292E-06 | | |
| LOC18789092 | PRUPE_1G564300 | WRKY 9 | Transcription factor | 0.4518 | 2.46166E-05 | | |
| LOC18793706 | PRUPE_1G223200 | WRKY 75 | Transcription factor | 0.3830 | 0.006826632 | | |
| LOC18785529 | PRUPE_2G302500 | WRKY 27 | Transcription factor | 0.3827 | 0.001237927 | | |

| | | | | | | | |
|---|---|---|---|---|---|---|---|
| LOC18778459 | PRUPE_4G017600 | WRKY 31 | Transcription factor | 0.3803 | 1.03023E-05 | | |
| LOC18775667 | PRUPE_5G106700 | WRKY 29 | Transcription factor | 0.2610 | 0.035693114 | | |
| LOC18774277 | PRUPE_6G230600 | WRKY 7 | Transcription factor | 0.2496 | 0.000424897 | | |
| LOC18791881 | PRUPE_1G283500 | WRKY 57 | Transcription factor | -0.2021 | 0.028263556 | | |
| LOC18766660 | PRUPE_8G265900 | WRKY 69 | Transcription factor | -0.2529 | 0.00483786 | | |
| LOC18782159 | PRUPE_3G262100 | WRKY 4 | Transcription factor | -0.2851 | 0.00016108 | | |
| LOC18788035 | PRUPE_3G002300 | WRKY 47 | Transcription factor | -0.3078 | 0.014683513 | | |
| LOC18776508 | PRUPE_5G074200 | WRKY 15 | Transcription factor | -0.4099 | 0.000301886 | | |
| LOC18775103 | PRUPE_6G345100 | WRKY 74 | Transcription factor | -0.5348 | 0.004320413 | | |
| LOC18768233 | Prupe_8G087300 | EDS5 | Transporter | 0.2884 | 0.015860106 | NS | NS |

**Table S5:** list of some key players of the TNL downstream signaling pathway with their Prunus orthologs and their expression changes in the resistant and the susceptible accession in response to M. incognita infection at 2dpi. NS: Not statistically differentially expressed.
